# ARC binding to synaptic proteins is dispensable for canonical plasticity but required for learning-induced plasticity and memory

**DOI:** 10.64898/2026.11.30.770235

**Authors:** Ahmad Salamian, Agata Pytyś, Monika Puchalska, Małgorzata Grochowicz, G. Yiğit Ünlü, Tomasz Wójtowicz, Kasia Radwanska

## Abstract

Activity-regulated cytoskeleton-associated protein (ARC) is a key mediator of synaptic plasticity and memory formation. Structural studies have identified a peptide-binding pocket within the N-lobe of the ARC capsid-like domain that mediates interactions with multiple postsynaptic proteins, yet the physiological significance of this interaction interface remains unclear. Here, we used the CRISPR/Cas9 system to generate a knock-in mouse carrying a Pro217Phe substitution (ARC^P217F^) within the ARC peptide-binding pocket and examined its effects on synaptic function, circuit dynamics, and memory. The P217F mutation disrupted ARC interactions with glutamate receptor subunits, PSD-95, and CaMKIIα *in vivo*, despite elevated ARC protein levels. Surprisingly, ARC^P217F^ mice exhibited normal basal synaptic transmission, mGluR-dependent long-term depression, and high-frequency or theta-burst stimulation-induced long-term potentiation. In contrast, the mutation impaired long-term contextual fear memory while sparing learning, short-term memory, locomotor activity, and anxiety-like behavior. These behavioral deficits were accompanied by reduced training-induced hippocampal c-Fos expression, altered large-scale functional network organization, impaired learning-induced strengthening of CA3–CA1 synapses, and disrupted hippocampal metaplasticity. Together, these findings identify the ARC peptide-binding pocket as a critical molecular interface linking neuronal activity to experience-dependent synaptic and circuit remodeling. Our results demonstrate that ARC-dependent memory mechanisms rely on the assembly of functional protein complexes rather than ARC abundance alone and reveal that learning-induced plasticity can be dissociated from canonical forms of hippocampal LTP and LTD.

**Significance statement:** How neuronal activity is translated into persistent memories remains a central question in neuroscience. We show that a single amino acid substitution disrupting the peptide-binding pocket of ARC-a master regulator of synaptic plasticity-is sufficient to impair long-term memory without affecting canonical hippocampal LTP or LTD. Instead, the mutation prevents ARC from assembling postsynaptic signaling complexes, abolishes learning-induced synaptic strengthening, alters hippocampal network recruitment, and disrupts metaplasticity. These findings identify the ARC peptide-binding pocket as a molecular switch that couples neuronal activity to experience-dependent circuit remodeling and demonstrate that physiological memory formation depends on activity-driven protein interactions rather than on ARC abundance or canonical forms of synaptic plasticity alone.

## INTRODUCTION

Activity-regulated cytoskeleton-associated protein (ARC) is a neuronal immediate-early gene whose expression is rapidly induced by synaptic activity and behavioral experience ^1,2^. ARC has been implicated in multiple forms of synaptic plasticity, including long-term potentiation (LTP), long-term depression (LTD), and homeostatic synaptic scaling ^3,4^. Consistent with these functions, disruption of ARC signaling impairs long-term memory formation, cognitive flexibility and memory updating ^5–7^, whereas ARC dysregulation has been implicated in neuropsychiatric and neurodegenerative disorders, including anxiety ^8^, schizophrenia, Alzheimer’s disease, and substance use disorders ^9–14^. Despite extensive evidence linking ARC to synaptic and behavioral plasticity, the molecular mechanisms through which ARC translates neuronal activity into persistent circuit and behavioral changes remain incompletely understood.

ARC functions primarily through interactions with a diverse set of synaptic proteins that regulate glutamatergic transmission, receptor trafficking, and postsynaptic signaling ^15^. These interactions are dynamically controlled by neuronal activity and are thought to enable ARC to coordinate experience-dependent remodeling of synapses ^16^. Structural and biochemical studies have identified several protein-binding interfaces within ARC, including a conserved peptide-binding pocket located in the N-lobe of its capsid-like domain ^17^. This region mediates interactions with multiple postsynaptic proteins, including Stargazin, GKAP, WAVE1, IQSEC2, PSD-95-associated complexes, and NMDA receptor signaling components ^5,13,18,19^. However, although these interactions have been extensively characterized *in vitro*, their contribution to synaptic plasticity and memory formation *in vivo* remains largely unknown.

A highly conserved proline residue (P217) forms a critical component of this peptide-binding pocket. Mutations affecting P217 disrupt ARC binding to multiple synaptic partners and abolish peptide recognition by the N-lobe in biochemical assays ^5^. These findings suggest that P217-dependent interactions may represent a central mechanism through which ARC regulates synaptic function. Nevertheless, whether this molecular interaction surface is required for neuronal activity-dependent plasticity, circuit recruitment, and memory formation has not been investigated.

Here, we generated a CRISPR/Cas9 knock-in mouse line carrying a Pro217Phe substitution (ARC^P217F^) to determine the physiological significance of the ARC peptide-binding pocket. We show that disruption of P217 selectively impairs ARC interactions with postsynaptic proteins without affecting basal synaptic transmission or canonical hippocampal LTP and LTD. In contrast, the mutation disrupts learning-induced hippocampal activation, alters large-scale functional network organization, impairs experience-dependent synaptic strengthening and metaplasticity, and results in deficits in long-term contextual fear memory. These findings identify P217 as a critical structural determinant of ARC function and demonstrate that ARC-mediated protein interactions are specifically required for learning-induced plasticity and memory consolidation.

## RESULTS

### ARC^P217F^ disrupts ARC interactions but not basal synaptic plasticity

Structural studies identified Proline 217 (P217) within the ARC N-lobe peptide-binding pocket as a critical determinant of ARC interactions with synaptic proteins ^5,7^. To investigate the physiological significance of this interaction surface, we generated a CRISPR/Cas9 knock-in mouse line carrying a Pro217Phe substitution (ARC^P217F^) (**Figure 1a,b**). ARC^P217F^ mice were viable, fertile, and displayed no gross abnormalities in brain morphology (**Figure 1c**).

**Figure 1.**
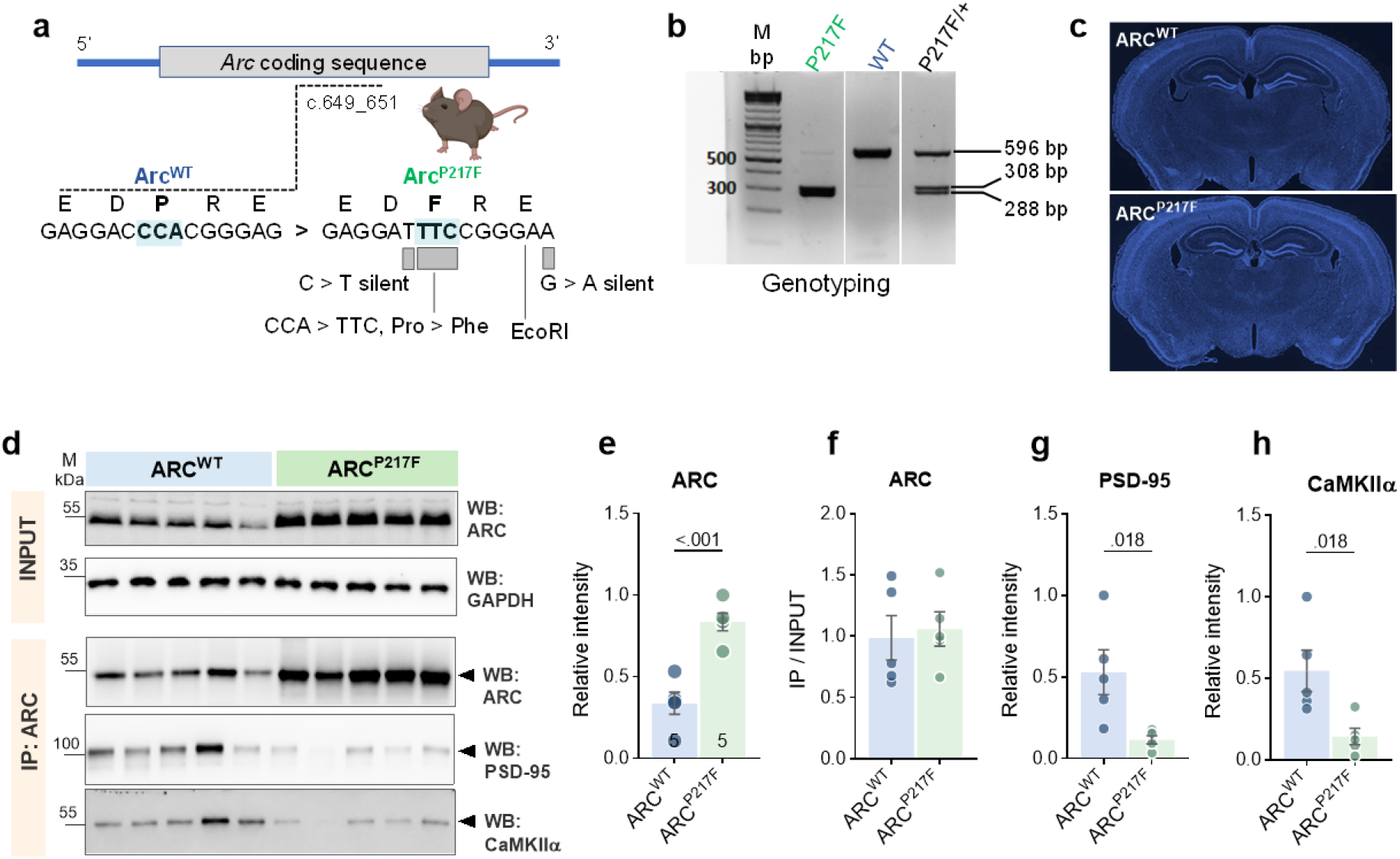
Generation of ARC^P217F^ knock-in mice. **(a)** The *Arc* gene substitution of CCA for TTC sequence results in exchange of Proline (P) for Phenylalanine (F) in the position of amino acid 217 (ARC^P217F^). **(b)** Representative gel image for genotyping of ARC^WT^ and ARC^P217F^ mice. **(c)** Representative images of whole brain sections stained with the nuclear marker DAPI. **(d)** Immunoblots of ARC, GAPDH (loading control), and ARC interactors PSD-95 and CaMKIIα in naïve ARC^WT^ and ARC^P217F^ mutant mice. PSD-95 and CaMKIIα co-immunoprecipitated with ARC from ARC^WT^ hippocampal lysates, whereas these interactions were impaired in ARC^P217F^ mutant mice. **(e-h)** Quantification of immunoblot band intensities following co-immunoprecipitation of ARC with postsynaptic proteins. Data show increased ARC expression in ARC^P217F^ mice, whereas the interactions of ARC with PSD-95 and CaMKIIα were significantly reduced in ARC^P217F^ mice compared with ARC^WT^ mice (Student’s *t*-test). **(f)** The lack of a difference in the ARC IP/input ratio between genotypes indicates comparable immunoprecipitation efficiency. Data are presented as mean ± S.E.M.

We tested whether the mutation disrupts interactions with synaptic proteins *in vivo* (**Figure 1d**). We found that naïve knock-in mice had higher hippocampal ARC levels (**Figure 1e**). However, despite increased basal ARC levels, co-immunoprecipitation from hippocampal homogenates of naïve mice revealed that the P217F substitution abolished ARC interactions with the synaptic proteins PSD-95 and CaMKIIα (**Figure 1g,h**), confirming that P217 is required for ARC binding to postsynaptic signaling complexes.

To determine whether disruption of the ARC peptide-binding pocket affects basal synaptic function, we next examined hippocampal transmission and plasticity in acute slices (**Figure 2**). Field excitatory postsynaptic potential (fEPSP) recordings at Schaffer collateral–CA1 synapses revealed no differences between ARC^P217F^ and ARC^WT^ mice in input-output relationships (**Figure 2b**) or paired-pulse ratio (**Figure 2c**), indicating that basal synaptic transmission and short-term synaptic plasticity were preserved. Likewise, canonical forms of long-term synaptic plasticity were unaffected in knock-in mice. Neither mGluR-dependent long-term depression (LTD), induced by DHPG (**Figure 2d**) or paired-pulse low-frequency stimulation (PP-LFS; **Figure 2e**), nor long-term potentiation (LTP), induced by high-frequency stimulation (HFS; **Figure 2f**) or a theta-burst stimulation protocol (TBS; **Figure 2g**), differed between genotypes.

**Figure 2.**
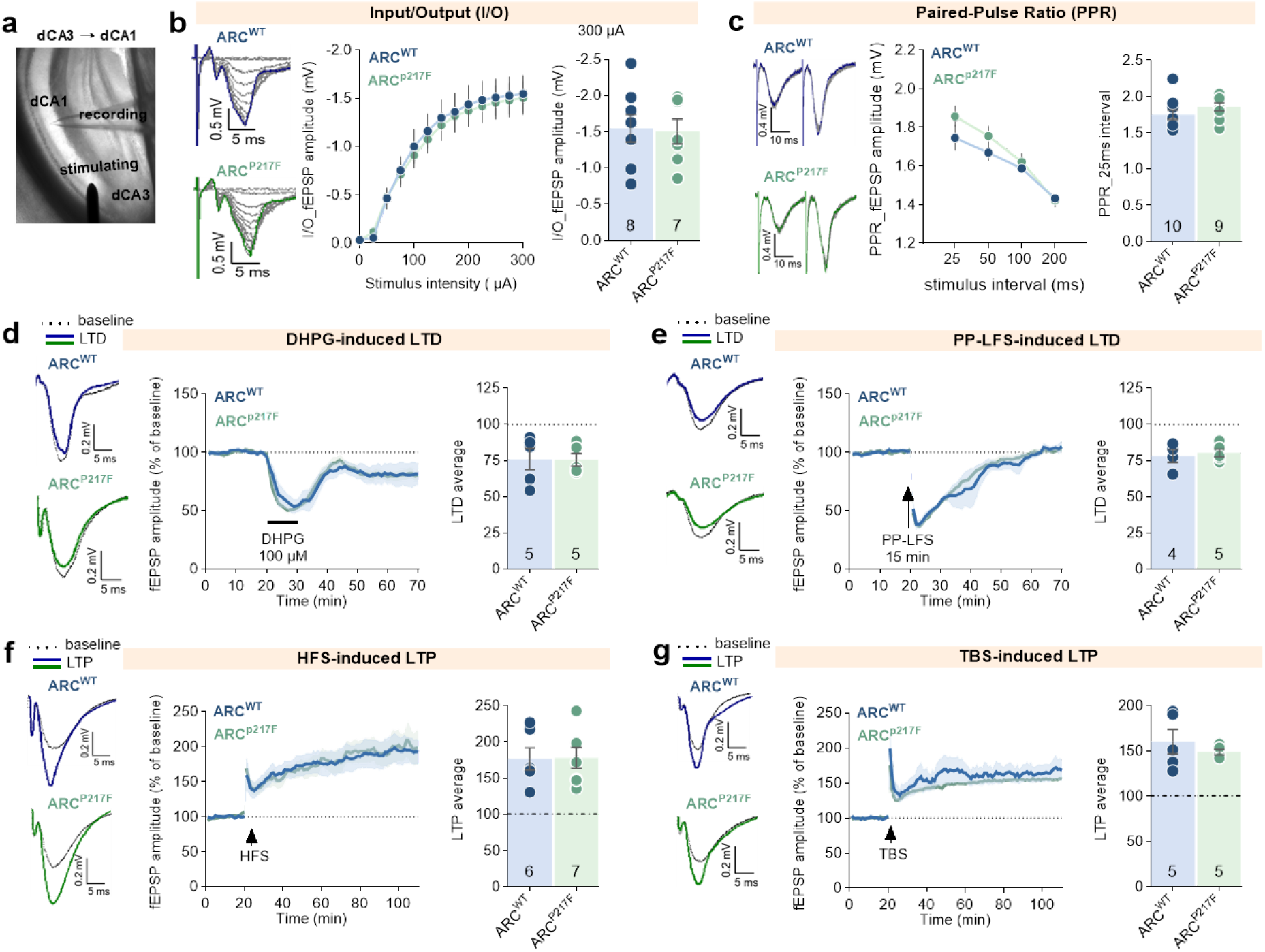
ARC^P217F^ mice exhibit no impairments of basal synaptic transmission, LTP or LTD. **(a)** A representative image of the dorsal CA1 hippocampal slice showing a stimulating electrode in the Schaffer collaterals and a recording electrode in the *stratum radiatum*. **(b-c)** No difference in baseline synaptic transmission between the ARC^P217F^ (*n* = 8) and ARC^WT^ male mice (n = 7). **(b)** Summary of the I/O data analysis and representative signal traces showing postsynaptic responses evoked by increasing stimulation intensities (0-300 μA, interval 25 μA) (ARC^WT^, *n* = 18/8 slices/mice; ARC^P217F^, *n* = 14/7 slices/mice). **(c)** Summary of the paired-pulse ratio (PPR) test analysis (ARC^WT^, *n* = 19/10 slices/mice; ARC^P217F^, *n* = 16/9 slices/mice) and representative traces with 25 ms interstimulus interval. **(d-g)** Long-term synaptic plasticity analyzed by LTD or LTP does not differ in knock-in mice compared to the WT. **(d)** mGluR-dependent LTD was induced by either DHPG (100 μM for 10 min) (ARC^WT^, *n* = 5/5 slices/mice; ARC^P217F^, *n* = 5/5 slices/mice) or **(e)** PP-LFS (1 Hz for 15 min, 50 ms interpulse interval) (ARC^WT^, *n* = 4/4 slices/mice; ARC^P217F^, *n* = 5/5 slices/mice) following 20 min baseline recording and continued for additional 50 min after stimulation. **(f)** LTP was induced by 4 trains of high frequency stimulation (HFS) (100 Hz × 4) (ARC^WT^, *n* = 6/6 slices/mice; ARC^P217F^, *n* = 7/7 slices/mice) or a theta-burst stimulation (TBS) protocol (ten trains at 10 s intertrain intervals, each train consisted of 4 bursts at 5 Hz, with each burst containing four stimuli at 100 Hz) (ARC^WT^, *n* = 5/5 slices/mice; ARC^P217F^, *n* = 5/5 slices/mice) following 20 min baseline recording and continued for an additional 90 min after stimulation. Data are presented as mean ± S.E.M.

Together, these findings demonstrate that P217 is essential for ARC interactions with postsynaptic proteins but dispensable for basal synaptic transmission and canonical hippocampal plasticity.

### ARC^P217F^ selectively impairs long-term memory

To determine whether disruption of the ARC peptide-binding pocket affects cognitive function, we examined ARC^P217F^ and ARC^WT^ male mice in a series of behavioral assays. During contextual fear conditioning (CFC) (**Figure 3a**), ARC^P217F^ mice displayed normal freezing behavior before shock presentation and acquired conditioned fear similarly to ARC^WT^ controls during training (**Figure 3b**). Likewise, short-term memory tested 1 h after training was unaffected by the mutation, as both genotypes exhibited comparable freezing levels during re-exposure to the conditioning context (**Figure 3c**). Thus, ARC^P217F^ male mice showed intact fear learning and short-term memory (STM).

**Figure 3.**
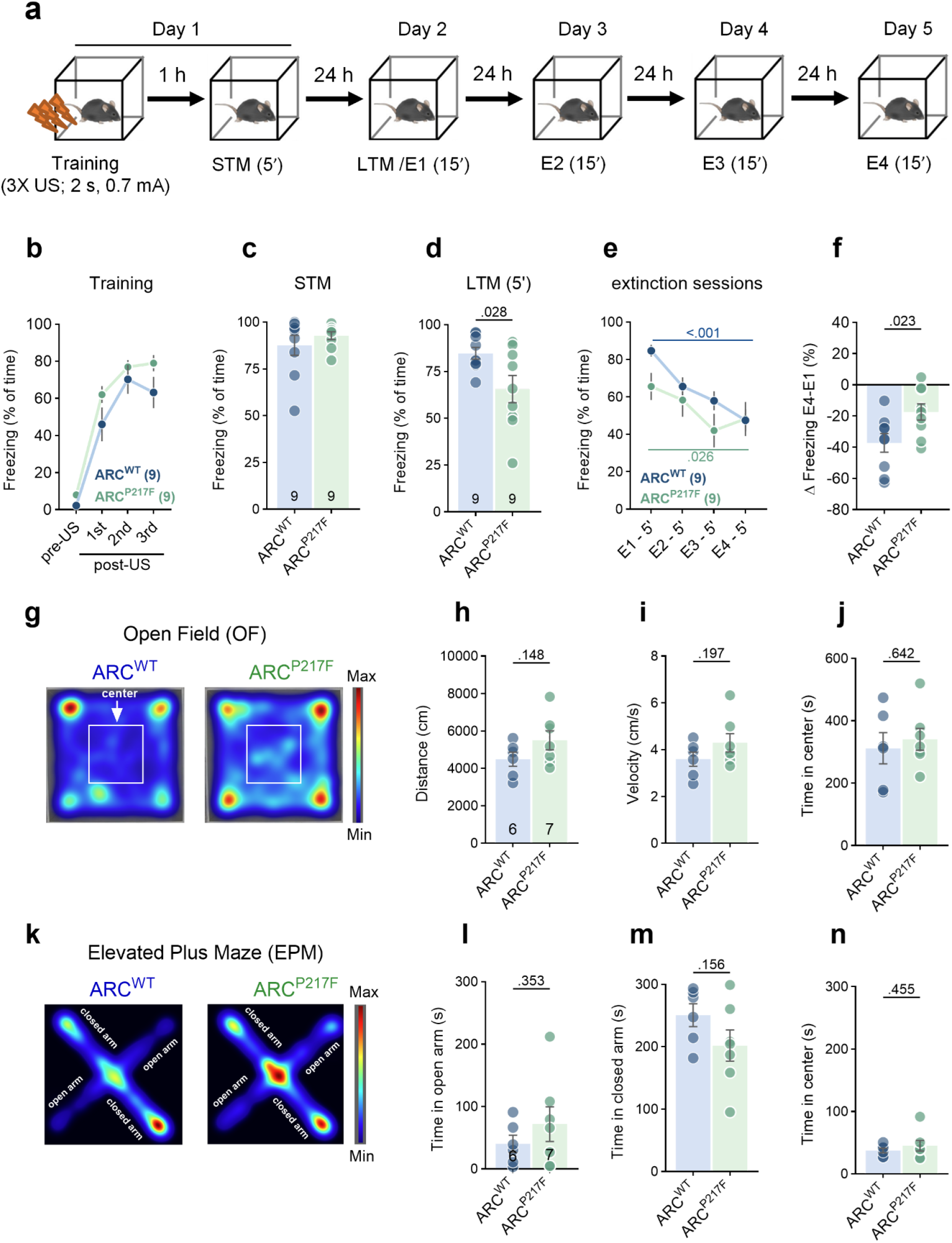
ARC^P217F^ male mice exhibit impaired long-term contextual fear memory, with no differences in locomotor activity or anxiety-like behavior. **(a)** Experimental timeline; ARC^P217F^ (*n* = 9) and ARC^WT^ (*n* = 9) male mice underwent CFC test for five consecutive days. US: unconditioned stimulus, STM: short-term memory, LTM: long-term memory, E1-E4: extinction sessions 1-4. **(b-f)** Summary of freezing levels data during CFC (before US and after 1st, 2nd, and 3rd US (footshocks: 0.7 mA for 2 s)) (b), STM test (c), LTM test (the first 5 min of E1 (d), the first 5 minutes of extinction sessions (E1-E4) (e), and difference in extinction levels between E1 and E4 (f). ARC^P217F^ mice show less freezing during the LTM test, but not STM test compared with WT mice (Student’s *t*-test). Data of freezing level difference between last (E4) and first (E1) extinction sessions demonstrate significant difference between genotypes (Student’s *t*-test) (f). **(g-n)** ARC^P217F^ (*n* = 7) and ARC^WT^ (*n* = 6) male mice underwent OF and EPM tests. **(g)** Heatmaps representing time spent in the open field (OF) arena. **(h-j)** Summary of the OF behavioral data analysis show no significant differences in the activity of ARC^P217F^ mice compared with ARC^WT^ (Student’s *t*-test). **(k)** Heatmaps showing time spent per zone of the elevated plus maze (EPM). **(l-n)** Summary of the EPM behavioral data analysis indicates no significant differences in time spent in the open and closed arms between ARC^P217F^ and ARC^WT^ mice (Student’s *t*-test). Data are presented as mean ± S.E.M.

In contrast, the mutation impaired long-term memory (LTM). During the memory test conducted 24 h after training, ARC^P217F^ males exhibited significantly reduced freezing compared with ARC^WT^ controls (**Figure 3d**). These findings indicate that P217-dependent ARC signaling is required for long-term contextual fear memory formation.

We next assessed extinction of conditioned fear during repeated context re-exposure across four consecutive days (**Figure 3a**). Although both genotypes showed progressive extinction of freezing behavior (**Figure 3e, Figure S3**), ARC^P217F^ males exhibited reduced extinction compared with ARC^WT^ mice, as reflected by a smaller decrease in freezing between the first and last extinction sessions (**Figure 3f**). These results are consistent with weaker long-term fear memory formation in male mutants.

To exclude potential confounding effects of altered locomotor activity or anxiety-like behavior, a new cohort of male mice was examined in the open field (OF) and elevated plus maze (EPM). ARC^P217F^ mice showed normal locomotor activity, with no differences in total distance traveled or movement velocity (**Figure 3h–j**). Similarly, performance in the EPM did not differ between genotypes, indicating normal anxiety-like behavior (**Figure 3l–n**).

The CFC, OF and EPM tests were also conducted in females. Similar behavioral changes were observed in ARC^P217F^ females as in males, however, they did not reach statistical significance (**Figure S2 and Figure S3)**.

Together, these findings demonstrate that disruption of the ARC peptide-binding pocket selectively impairs long-term memory formation while sparing fear learning, short-term memory, locomotor activity, and anxiety-related behavior.

### ARC^P217F^ reduces training-induced hippocampal recruitment

Because ARC^P217F^ mice exhibited impaired long-term contextual fear memory, we next asked whether the mutation alters neuronal recruitment during memory formation and recall. To address this, we quantified c-Fos expression across hippocampal (**Figure 4**), cortical, and amygdalar circuits (**Figures S5 and S6**) following CFC and memory retrieval. Analyses were restricted to male mice, in which the behavioral phenotype was most pronounced. In this cohort, we replicated the LTM deficit observed in ARC^P217F^ mice (**Figure S4**).

**Figure 4.**
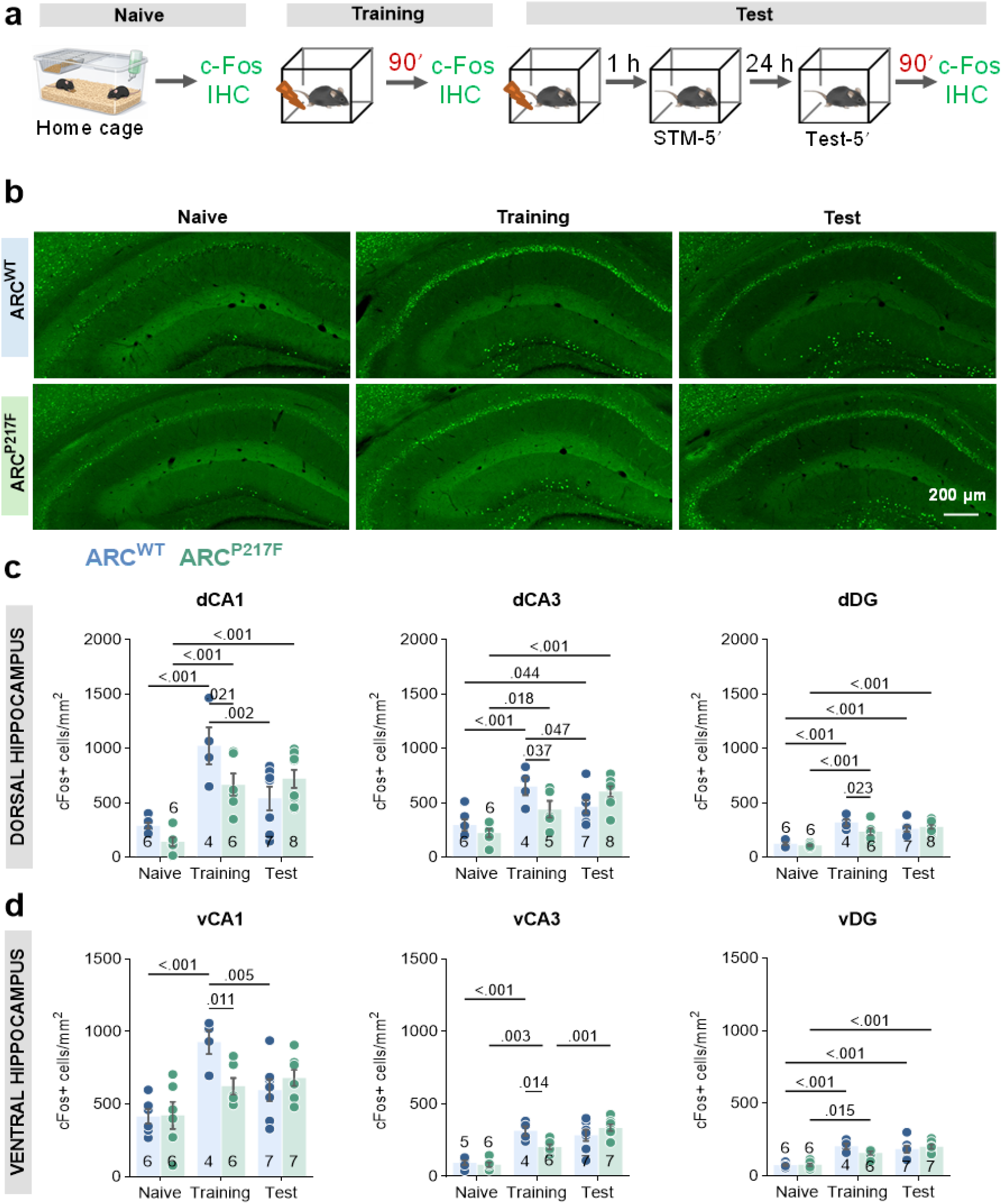
ARC^P217F^ mutation alters training-induced c-Fos expression in the hippocampus. **(a)** Experimental timeline scheme. Mice were sacrificed for c-Fos analysis in home cages ( naïve) or 90 min after CFC training (Training) or 90 min after memory recall test (Test). **(b)** Representative microscopic immunofluorescent images of dorsal hippocampus CA1 area immunostained for c-Fos. **(c, d)** Data represent significantly different patterns of c-Fos density in dorsal and ventral hippocampus in ARC^P217F^ mice compared with ARC^WT^. There are significantly less c-Fos-positive cells after fear training in the mutants compared with ARC^WT^ mice in all subregions of the dorsal hippocampus **(c)** (two-way ANOVA with Fisher’s LSD tests for planned comparisons, dCA1: effect of training: F(2, 31) = 21.6, *P* < 0.001, genotype: F(1, 31) = 1.99, *P* = 0.168, interaction: F(2, 31) = 4.31, *P* = 0.022; dCA3: effect of training: F(2, 30) = 15.1, *P* < 0.001, genotype: F(1, 30) = 0.973, *P* = 0.332, interaction: F(2, 30) = 4.48, *P* = 0.020; dDG: effect of training: F(2, 31) = 32.7, *P* < 0.001, genotype: F(1, 31) = 2.23, *P* = 0.145, interaction: F(2, 31) = 2.59, *P* = 0.091) and ventral hippocampus (**d**) (two-way ANOVA, vCA1: effect of training: F(2, 30) = 11.7, *P* < 0,001, genotype: F(1, 30) = 1.40, *P* = 0.246, interaction: F(2, 30) = 3.79, *P* = 0.034; vCA3: effect of training: F(2, 29) = 37.4, *P* < 0.001, genotype: F (1, 29) = 1.11, *P* = 0.300, interaction: F(2, 29) = 4.40, *P* = 0.022). Data are presented as mean ± S.E.M. The number of mice used for each brain region analysis is indicated at the bottom of the first related graph bar. dCA1: dorsal Cornu Ammonis 1, DG: Dentate Gyrus, v: ventral.

Baseline c-Fos expression did not differ between genotypes in any analyzed region **(Figure 4; Figures S5 and S6**). Fear conditioning robustly increased c-Fos expression throughout the dorsal and ventral hippocampus of ARC^WT^ mice compared with naïve controls. In contrast, ARC^P217F^ mice exhibited significantly reduced training-induced c-Fos expression across all examined hippocampal subregions (**Figure 4c,d**). During memory retrieval, ARC^WT^ mice also showed elevated hippocampal c-Fos expression relative to naïve animals. However, unlike during training, c-Fos levels did not differ between genotypes at this stage (**Figure 4c,d**).

Outside the hippocampus, training-induced activation of the medial prefrontal cortex and amygdala was largely unaffected by the mutation (**Figures S5 and S6**). In contrast, memory retrieval elicited greater activation of all examined medial prefrontal cortical regions, as well as the central medial amygdala (CEAm) and basomedial amygdala (BMA), in ARC^P217F^ mice relative to ARC^WT^ controls (**Figures S5 and S6**).

Together, these findings demonstrate that disruption of the ARC peptide-binding pocket selectively impairs hippocampal recruitment during memory formation while sparing hippocampal activation during recall. The increased engagement of prefrontal and amygdalar circuits during retrieval further suggests that ARC^P217F^ mice recruit altered neural networks to support memory expression.

### ARC^P217F^ alters large-scale functional network dynamics during memory processing

Because memory formation requires coordinated activity across distributed brain circuits, we next examined whether disruption of the ARC peptide-binding pocket alters large-scale patterns of neuronal co-activation. We generated c-Fos-based functional connectivity networks from hippocampal, cortical, and amygdalar regions collected from naïve mice and from mice sacrificed following CFC (Training) or memory retrieval (Test) (**Figure 5a**).

**Figure 5.**
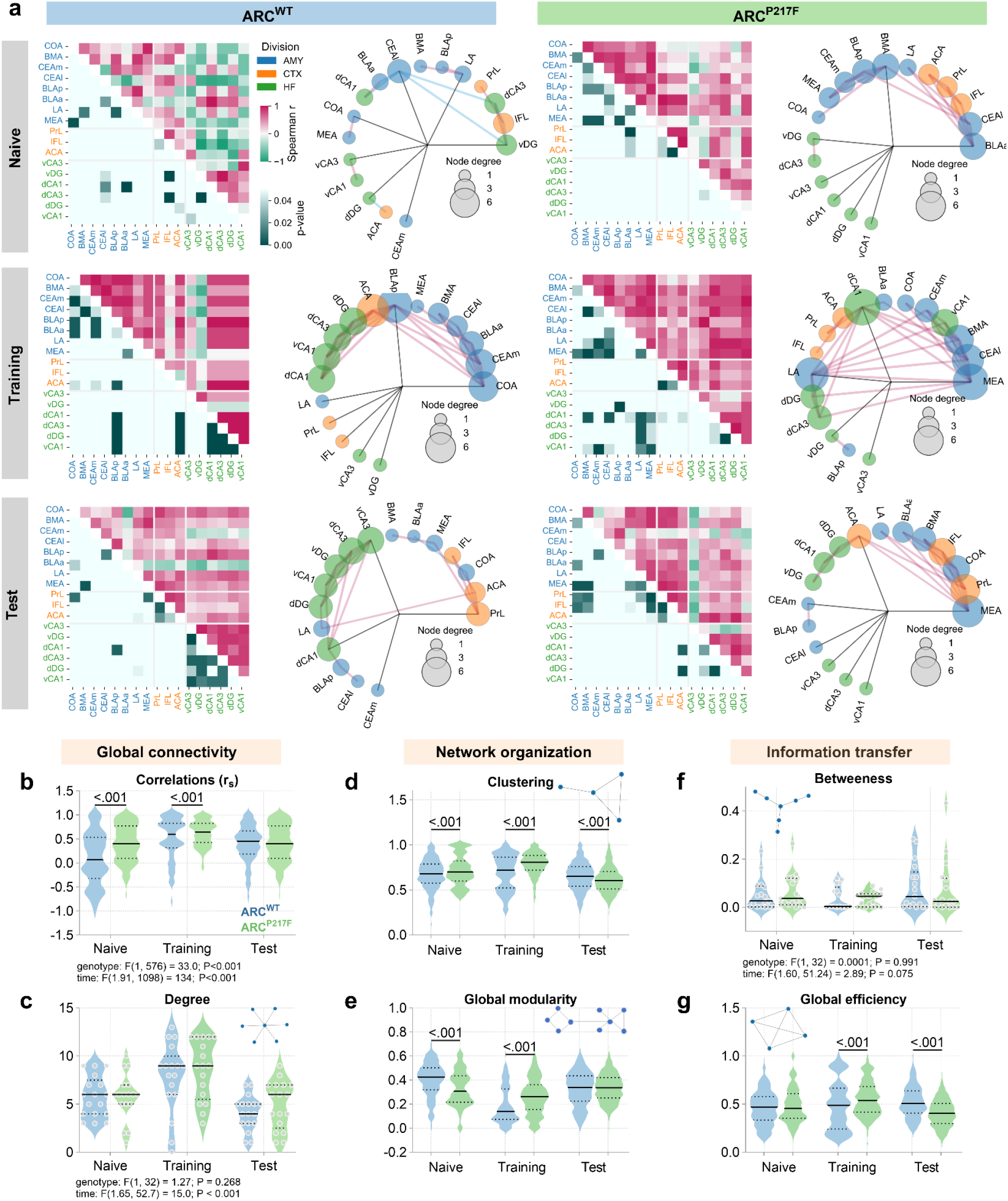
ARC^P217F^ alters functional brain network organization during memory processing. **(a)** c-Fos-based functional connectivity networks in naïve, Training, and Test groups of ARC^WT^ (left) and ARC^P217F^ (right) mice. Correlation matrices show pairwise Spearman correlations between hippocampal (HF, green), cortical (CTX, orange), and amygdalar (AMY, blue) regions. Circular plots illustrate community organization derived from significant correlations. Node size reflects degree centrality; pink and blue edges indicate positive and negative correlations, respectively. **(b–c)** Global connectivity measures. **(b)** Distribution of pairwise correlation coefficients and **(c)** mean node degree. ARC^P217F^ mice exhibited stronger overall functional connectivity during the naïve and Training conditions, whereas degree was influenced by behavioral stage but not genotype. **(d–e)** Network organization measures. **(d)** Global clustering coefficient and **(e)** global modularity. ARC^P217F^ mice showed altered clustering and modular organization across behavioral states, indicating abnormal network reconfiguration during learning and retrieval. **(f–g)** Information transfer measures. **(f)** Mean between centrality and **(g)** global efficiency. Betweenness centrality was unaffected by genotype, whereas global efficiency was increased in ARC^P217F^ mice during Training but reduced during Test. Violin plots show median and interquartile range.

In ARC^WT^ mice, learning was associated with a marked reorganization of network architecture. Relative to the naïve animals, Training increased functional connectivity between hippocampal, cortical, and amygdalar regions, resulting in a more integrated network. During memory retrieval, network organization shifted toward stronger hippocampal clustering and more selective long-range interactions, consistent with experience-dependent circuit refinement (**Figure 5a**).

In contrast, ARC^P217F^ mice exhibited altered network organization across all behavioral conditions. Even in the naïve state, mutant mice displayed stronger and more widespread co-activation patterns, particularly within amygdalar circuits. Community analysis revealed reduced anatomical segregation and increased interactions between functional modules compared with ARC^WT^ mice. Moreover, several amygdalar regions, including basolateral amygdala, anterior part (BLAa), central amygdala, medial part (CEAm), and medial amygdala (MEA), emerged as prominent network hubs in ARC^P217F^ mice, whereas ARC^WT^ networks showed a more distributed and condition-dependent hub organization involving both hippocampal and cortical regions (**Figure 5a**).

Quantitative network analysis confirmed these observations. Mean correlation strength was significantly higher in ARC^P217F^ mice in the naïve and Training conditions (**Figure 5b**), indicating enhanced global functional connectivity. In both genotypes, mean node degree increased during Training and declined during Test (**Figure 5c**), suggesting learning-induced formation of additional functional connections. However, network topology differed substantially between genotypes. ARC^P217F^ mice exhibited elevated clustering in the naïve and Training conditions but reduced clustering in Test (**Figure 5d**), indicating abnormal regulation of local network organization. Similarly, network modularity differed between genotypes across behavioral stages, revealing altered reorganization of functional communities during learning and retrieval (**Figure 5e**).

Measures of information transfer further highlighted genotype-dependent network dynamics. Whereas mean betweenness centrality was unaffected by genotype (**Figure 5f**), global efficiency was significantly increased in ARC^P217F^ mice in Training but reduced in Test compared with ARC^WT^ controls (**Figure 5g**). These findings suggest that learning induces excessive network integration in mutant mice, while memory retrieval is associated with less efficient communication across distributed circuits.

Together, these results demonstrate that the ARC^P217F^ mutation alters the normal reorganization of large-scale functional networks during memory processing. Impaired memory formation in mutant mice is accompanied by increased connectivity and network efficiency during learning, followed by reduced clustering and communication efficiency during memory retrieval.

### ARC^P217F^ disrupts learning-induced interactions between ARC and postsynaptic proteins

Because ARC^P217F^ mice exhibited reduced hippocampal activation following CFC, we next asked whether the mutation disrupts ARC interactions with postsynaptic signaling complexes during memory formation. Since ARC expression is strongly induced by neuronal activity, we examined protein interactions following CFC, when ARC levels are elevated ^20^.

To this end, ARC^P217F^ and ARC^WT^ mice underwent CFC and were sacrificed 15 min after training (**Figure 6a**). Hippocampal lysates were subjected to ARC co-immunoprecipitation followed by immunoblot analysis of ARC and established ARC-interacting proteins, including GluN2A, GluN2B, GluA1, PSD-95, and CaMKIIα (**Figure 6b; Figures S7 and S8**).

**Figure 6.**
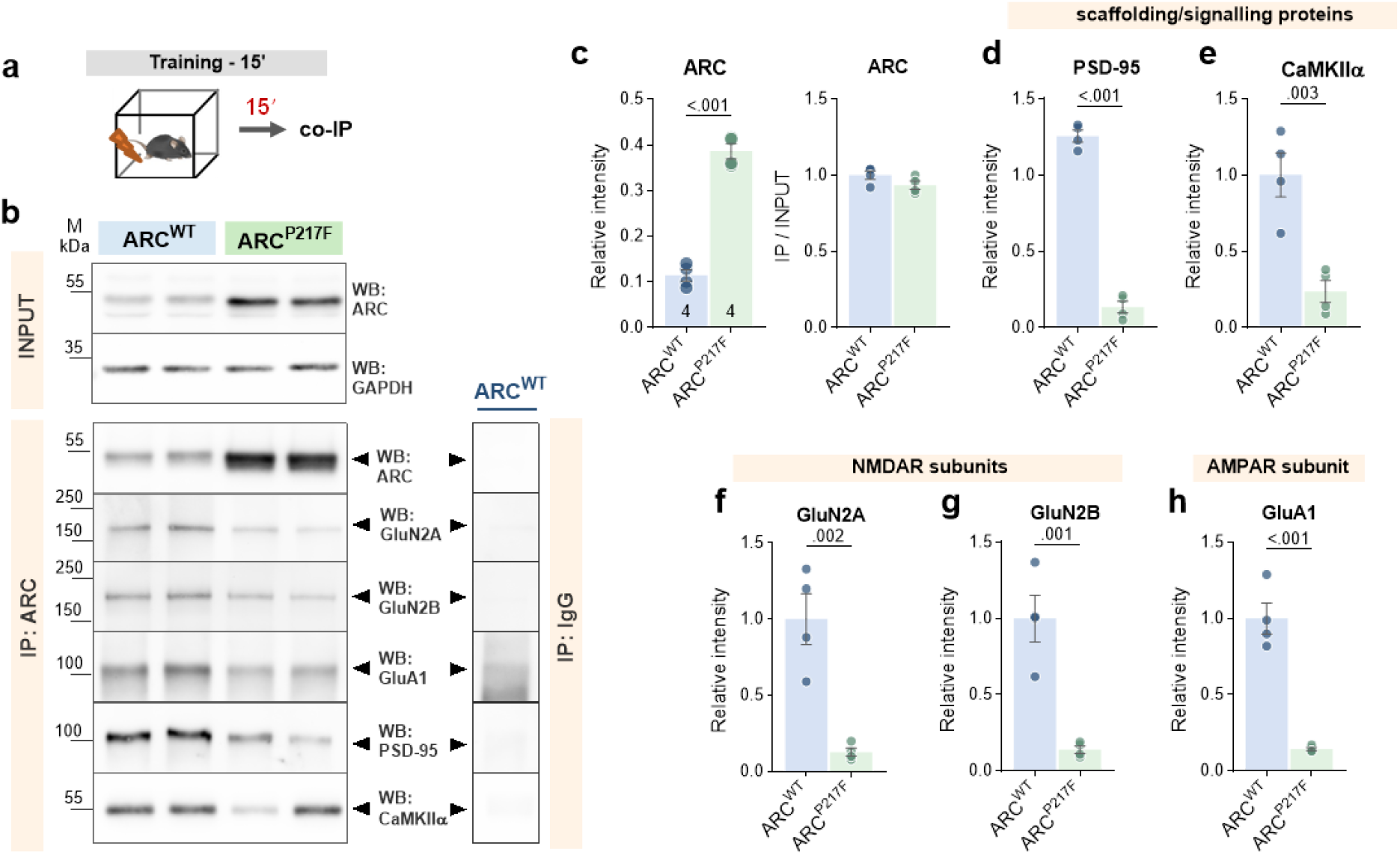
ARC^P217F^ mutation disrupts ARC interactions with postsynaptic proteins in the hippocampus. **(a)** Scheme of experimental timeline. Mice (*n* = 4 mice per group) were sacrificed 15 min after CFC for investigation of ARC interaction with postsynaptic proteins using co-immunoprecipitation (co-IP) technique. **(b)** Immunoblots of ARC, GAPDH (loading control) and ARC interactors: GluN2A, GluN2B, GluA1, PSD-95, and CaMKIIα. These proteins co-immunoprecipitate with ARC in ARC^WT^ mouse hippocampi lysates, whereas these interactions are impaired in ARC^P217F^ mutant mice. Additionally, IP: IgG (isotype control, non-immune IgG) results are shown which serves as a control for unspecific signals. **(c-h)** Quantification of immunoblot band intensities following co-IP of ARC with postsynaptic proteins. Data demonstrate siginificant increase in ARC expression in ARC^P217F^ mice, while the interaction of ARC^P217F^ with GluN2A, GluN2B, GluA1, PSD-95, and CaMKIIα compared to ARC^WT^ after fear training is significantly decreased (Student’s *t*-test). **(c)** The lack of difference in the ARC IP/input ratio between genotypes indicates comparable immunoprecipitation efficiency. Data are presented as mean ± S.E.M.

As in the naïve controls (**Figure 1**), ARC levels were elevated in ARC^P217F^ mice after training (**Figure 6c, left**). However, ARC immunoprecipitation efficiency did not differ between genotypes, as indicated by comparable ARC IP-to-input ratios (**Figure 6c, right**). Consistent with the disruption of the ARC peptide-binding pocket, the P217F mutation markedly reduced the association of ARC with all examined postsynaptic proteins (**Figure 6d–h**). Thus, the reduced recovery of synaptic proteins in ARC^P217F^ samples cannot be attributed to differences in ARC abundance or pull-down efficiency.

Together, these findings demonstrate that P217 is required for assembly of ARC-containing postsynaptic signaling complexes in the hippocampus. The persistent disruption of ARC interactions following learning provides a molecular mechanism that may underlie the deficits in hippocampal recruitment, and long-term memory observed in ARC^P217F^ mice.

### ARC^P217F^ impairs learning-induced CA3–CA1 strengthening

Because ARC^P217F^ mice exhibited impaired long-term memory, reduced training-induced hippocampal activation and ARC^P217F^ interactions with synaptic proteins, we next asked whether the mutation affects experience-dependent functional modifications of Schaffer collateral–CA1 synapses. To address this, ARC^P217F^ and ARC^WT^ male mice underwent CFC and were sacrificed either 15 min or 24 h after training, or 15 min after memory retrieval (**Figure 7a; Figure S9**). naïve mice served as controls. Synaptic transmission was assessed by recording field excitatory postsynaptic potentials (fEPSPs) in the stratum radiatum of dorsal CA1 while stimulating Schaffer collateral inputs (**Figure 7b**).

**Figure 7.**
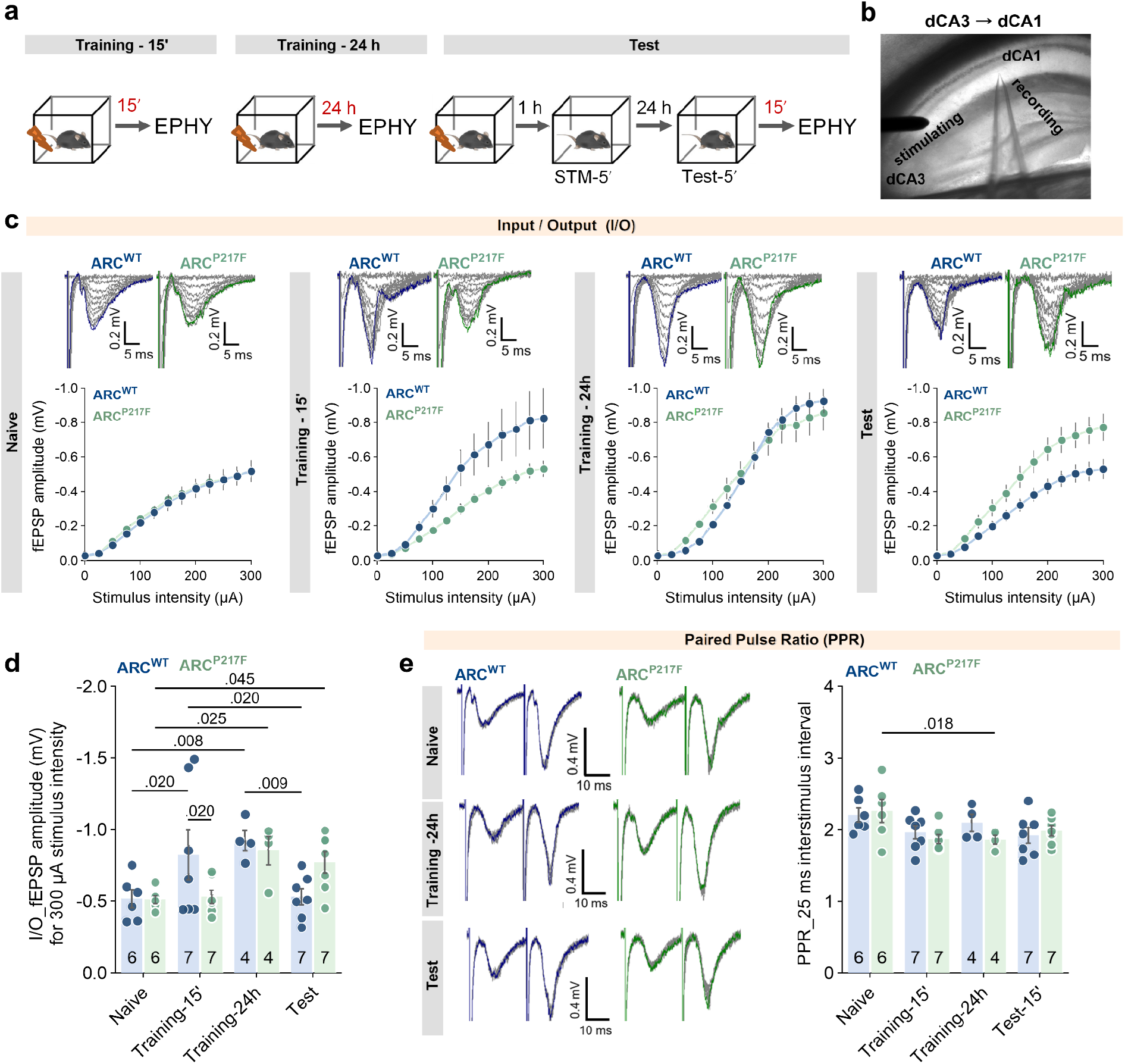
The ARC^P217F^ mutation impairs training-induced changes in postsynaptic responses. **(a)** Scheme of experimental timeline. Mice were sacrificed 15 min or 24 h after fear training or 15 min after recall test for field potential electrophysiology recordings (EPHYS). **(b)** Representative image of dorsal CA1 hippocampal slices used for field potential recordings, exhibiting stimulating electrode in Schaffer collaterals and recording electrode in the *stratum radiatum* of dCA1. **(c)** Representative input/output traces of the field potential recordings from experimental groups across genotypes. Input/output (I/O) data show no difference between the genotypes in the naïve mice (*n* = 14/6 slices/mice; for each genotype) and 24 h after fear training (*n* = 12/4 slices/mice; for each genotype), however, exhibit a decrease output 15 min after fear training (*n* = 22/7 slices/mice; for each genotype) and an increase 15 min after recall test (ARC^WT^, *n* = 21/7 slices/mice; ARC^P217F^, *n* = 22/7 slices/mice) in ARC^P217F^ compared to ARC^WT^ mice. **(d)** Summary of data representing output from 300 μA action potential input related to four experimental groups show a significant decrease of fEPSP amplitude after fear training (*p* = 0.02) while an increase after recall test (*p* = 0.05) in ARC^P217F^ mice *vs* ARC^WT^ (two-way ANOVA with Fisher’s LSD test, effect of training F(3, 40) = 4.36, *P* = 0.009, genotype: F(1, 40) = 0.218, *P* = 0.643, interaction: F(3, 40) = 3.28, *P* = 0.030). **(e)** Representative traces of the PPR test with 25 ms interstimulus interval. Summary of the PPR data show no difference between genotypes in each experimental group. naïve mutant mice show a decrease in PPR compared to 24 h after fear training (two-way ANOVA with Fisher’s LSD test, effect of training: F (3, 40) = 4.06 *P* = 0.013, genotype: F (1, 40) = 0.480 *P* = 0.492, interaction: F (3, 40) = 0.787 *P* = 0.508). Data are presented as mean ± S.E.M.

Training significantly altered synaptic responses in a genotype-dependent manner. In ARC^WT^ mice, fEPSP amplitudes were increased both 15 min and 24 h after training compared with naïve controls, indicating learning-induced strengthening of CA3–CA1 synapses (**Figure 7c,d**). In contrast, ARC^P217F^ mice failed to exhibit this early enhancement and showed significantly lower fEPSP amplitudes than ARC^WT^ mice 15 min after training (**Figure 7d**). Increased synaptic responses were detected in mutant mice only 24 h after training. Following memory retrieval, ARC^P217F^ mice exhibited a modest increase in fEPSP amplitude relative to ARC^WT^ mice and naïve mutants (**Figure 7d**), consistent with the trend for elevated hippocampal activity observed during recall (**Figure 4**).

To determine whether these effects involved presynaptic mechanisms, we measured paired-pulse ratio (PPR) at all time points. PPR remained unchanged across experimental conditions in ARC^WT^ mice. In ARC^P217F^ mice, a reduction in PPR was observed only 24 h after training relative to naïve mutants (**Figure 7e**), suggesting presynaptic adaptations that emerge after learning.

Together, these findings demonstrate that ARC^P217F^ mice exhibit impaired learning-induced strengthening of Schaffer collateral–CA1 transmission despite normal basal synaptic transmission and intact canonical hippocampal LTP and LTD (**Figure 2**). These results identify P217-dependent ARC signaling as a critical regulator of experience-dependent, rather than basal, synaptic plasticity.

### ARC^P217F^ impairs hippocampal metaplasticity

Because ARC^P217F^ mice exhibited impaired learning-induced synaptic strengthening, we next asked whether the mutation also affects metaplastic mechanisms that regulate subsequent synaptic plasticity. To address this question, ARC^P217F^ and ARC^WT^ male mice underwent CFC and were sacrificed after training or memory retrieval (Test) (**Figure 8a; Figure S10**). Acute hippocampal slices were prepared for extracellular recordings in the dorsal CA1 region.

**Figure 8.**
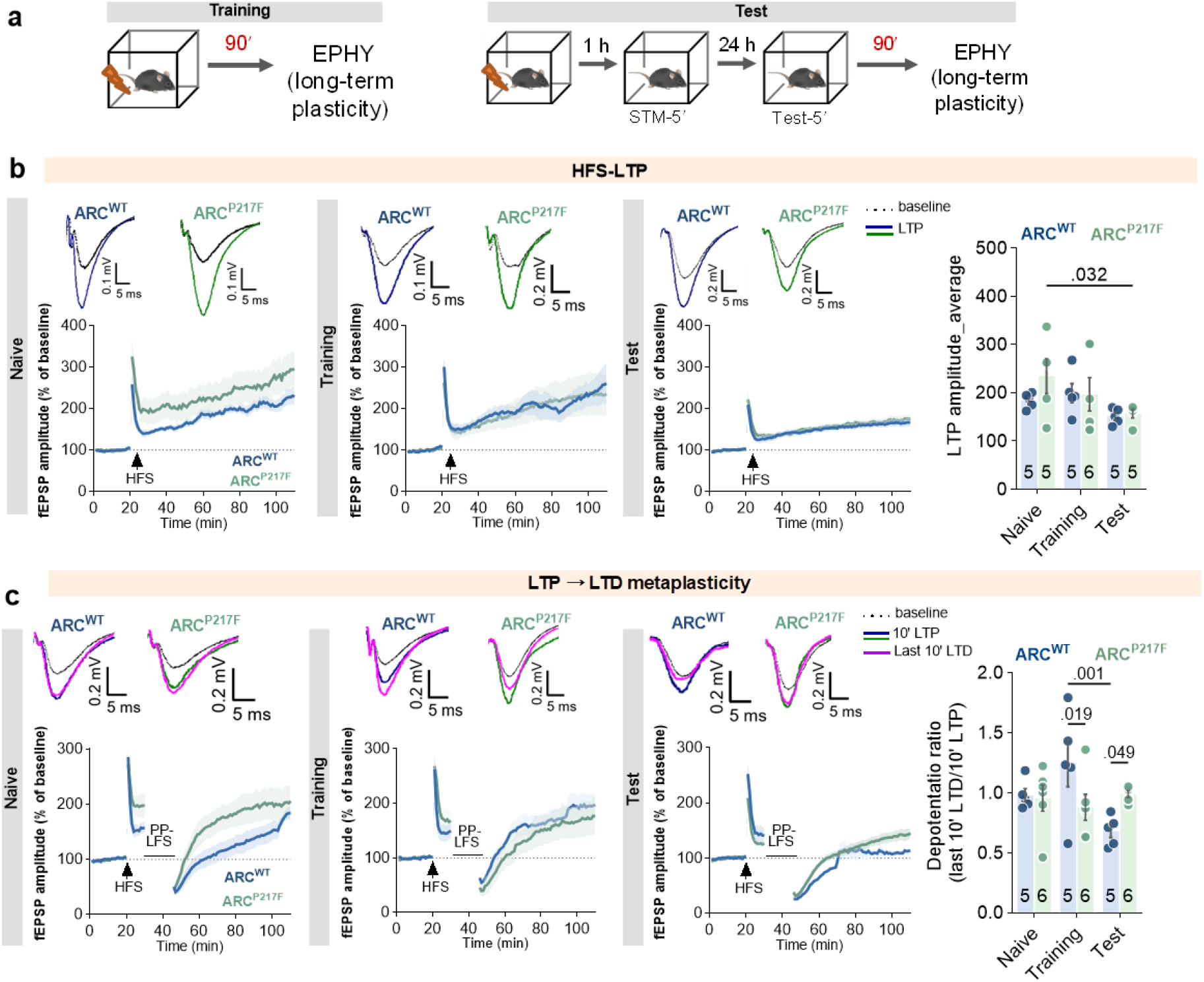
ARC^P217F^ mutation affects training-induced metaplasticity in the CA1. **(a)** Experimental timeline. Mice were sacrificed 90 min after fear training or memory retrieval (Test) for field potential electrophysiology recordings. Mice from home cages were included as naïve controls. **(b)** Data show no effect of the genotype on LTP induced by HFS (100 Hz × 4) in naïve mice (*n* = 5/5 slices/mice; for each genotype), and also after training (ARC^WT^, *n* = 5/5 slices/mice; ARC^P217F^, *n* = 6/6 slices/mice) or after test (*n* = 5/5 slices/mice; for each genotype). **(right)** Summary of mean LTP. **(c)** Depotentation of LTP by PP-1 Hz stimulation is weaker in ARC^WT^ (*n* = 5/5 slices/mice) compared with ARC^P217F^ mice (*n* = 6/6 slices/mice) after training, but it is more effective in ARC^WT^ (ARC^WT^, *n* = 5/5 slices/mice) after test compared with ARC^P217F^ (ARC^P217F^, *n* = 6/6 slices/mice). Depotentation levels show no differences in naïve mice between genotypes (ARC^WT^, *n* = 5/5 slices/mice; ARC^P217F^, *n* = 6/6 slices/mice). **(right)** Summary of depotentiation ratios calculated as the mean response during the last 10 min of LTD divided by the mean response during 10 min of LTP. The depotentiation ratio analysis shows a significant difference between ARC^WT^ and ARC^P217F^ mice after the training and test (two-way ANOVA with Fisher’s LSD test, effect of training F(2, 27) = 2.36, *P* = 0.114, genotype: F(1, 27) = 0.113, *P* = 0.739, interaction: F(2, 27) = 5.17, *P* = 0.013). Data are presented as mean ± S.E.M.

Consistent with our findings in naïve mice (**Figure 2**), HFS-induced LTP did not differ between genotypes under any experimental condition (**Figure 8b**). Similar levels of potentiation were observed in naïve mice, as well as after training and memory retrieval, indicating that canonical LTP remains intact in ARC^P217F^ mice despite deficits in learning-induced plasticity and upregulated ARC levels.

We next assessed metaplasticity by examining depotentiation induced by paired-pulse low-frequency stimulation (PP-LFS) following prior LTP induction. In naïve mice, depotentiation levels did not differ between genotypes (**Figure 8c**). In contrast, behavioral experience revealed marked genotype-dependent differences. Following training, ARC^WT^ mice exhibited significantly weaker depotentiation than ARC^P217F^ mice (**Figure 8c**), consistent with the enhanced synaptic strength observed in WT animals after learning (**Figure 7c,d**). Moreover, depotentiation in ARC^WT^ mice was more effective after memory retrieval relative to the training condition, whereas ARC^P217F^ mice failed to show this experience-dependent modulation **(Figure 8c**).

Together, these findings demonstrate that the ARC^P217F^ mutation does not impair canonical hippocampal LTP but disrupts the adaptive regulation of synaptic plasticity following learning. Thus, P217-dependent ARC signaling is required for experience-dependent metaplasticity in the hippocampus.

## DISCUSSION

ARC is a central regulator of synaptic plasticity and memory, yet the specific molecular mechanisms through which ARC controls experience-dependent neuronal adaptations remain incompletely understood. Here, we demonstrate that disruption of a single residue within the ARC N-lobe peptide-binding pocket is sufficient to uncouple ARC from multiple postsynaptic signaling proteins while leaving basal synaptic transmission and canonical hippocampal plasticity intact. Despite preserved LTP and LTD, ARC^P217F^ mice exhibited impaired long-term contextual fear memory, reduced hippocampal recruitment during learning, abnormal large-scale network reorganization, disrupted learning-induced strengthening of CA3–CA1 synapses, and deficits in hippocampal metaplasticity. Together, these findings identify P217-dependent ARC interactions as a critical molecular mechanism linking neuronal activity to experience-dependent circuit remodeling and memory consolidation.

The P217 residue is located within the N-lobe of the ARC capsid-like domain, a region previously shown to mediate interactions with several postsynaptic proteins, including AMPA and NMDA receptor-associated complexes and CaMKII ^5,7,18,21^. Consistent with these studies, the P217F mutation abolished ARC association with GluA1, GluN2A, GluN2B, PSD-95, and CaMKIIα *in vivo*. Importantly, these effects occurred despite elevated ARC protein levels in mutant mice, indicating that the observed phenotypes result from impaired molecular interactions rather than reduced ARC abundance. These findings support the emerging view that ARC functions as a signaling hub whose physiological actions depend on the assembly of specific protein complexes rather than on its expression level alone.

Another notable finding of the present study is the dissociation between canonical synaptic plasticity and memory. Although ARC has long been implicated in hippocampal plasticity ^3,4,22^, ARC^P217F^ mice displayed normal basal transmission, paired-pulse ratio, mGluR-dependent LTD, and HFS- or TBS-induced LTP. In contrast, the mutation profoundly disrupted learning-induced strengthening of CA3–CA1 synapses measured after contextual fear conditioning. These observations suggest that the molecular mechanisms engaged during behavioral learning differ from those recruited by artificial stimulation protocols in acute slices. Rather than serving as a general requirement for synaptic potentiation, P217-dependent ARC interactions appear to be specifically required for the adaptive synaptic modifications that occur during memory formation. This interpretation is consistent with the proposal that ARC primarily supports the persistence and refinement of experience-dependent plasticity rather than the induction of canonical forms of LTP or LTD ^23^.

The behavioral deficits observed in ARC^P217F^ mice were accompanied by reduced training-induced c-Fos expression throughout the dorsal and ventral hippocampus. Notably, this reduction was evident during learning but not during memory retrieval, suggesting that the mutation primarily affects neuronal recruitment during memory encoding. Because ARC expression is strongly induced in active neuronal ensembles ^22^, impaired formation of ARC-containing signaling complexes may reduce the ability of recently activated neurons to undergo the synaptic modifications necessary for stable memory allocation. This interpretation is further supported by the diminished learning-induced strengthening of Schaffer collateral–CA1 transmission observed shortly after conditioning.

Beyond local hippocampal effects, disruption of the ARC peptide-binding pocket altered large-scale patterns of functional connectivity. In agreement with former studies, wild-type mice displayed substantial network reorganization during learning and retrieval, characterized by dynamic changes in clustering, modularity, and efficiency ^24,25^. Although c-Fos correlation matrices do not reflect direct physical interactions between regions, our observations are in agreement with previous studies demonstrating that enhanced hippocampal–prefrontal theta synchronization during memory formation and recall is necessary for these processes ^26,27^. In contrast, ARC^P217F^ mice exhibited excessive connectivity and increased global efficiency during learning, followed by reduced clustering and communication efficiency during memory retrieval. These findings suggest that successful memory formation requires a balanced reconfiguration of distributed neural networks and that disruption of ARC-mediated signaling leads to abnormal circuit integration. Interestingly, retrieval in mutant mice was associated with increased activation of prefrontal and amygdalar regions, raising the possibility that alternative circuits may be recruited to compensate for deficient hippocampal processing. Similarly, impaired inter-regional synchronization has been linked to memory deficits resulting from genetic manipulations, neuropsychiatric disorders, or aging ^28–30^.

A particularly important finding is that ARC^P217F^ mice exhibited impaired experience-dependent metaplasticity despite normal canonical LTP. Following contextual fear conditioning, wild-type mice showed dynamic regulation of depotentiation, whereas mutants failed to exhibit appropriate learning-dependent modulation. Similarly, ArcKR mice, in which the temporal synaptic expression and turnover of ARC is dysregulated, exhibited reduced potentiation levels in LTD→LTP metaplasticity in the hippocampal CA1 region, while showing no differences in HFS-induced LTP ^31,32^. Metaplasticity is thought to maintain network stability while preserving the capacity for future plastic changes ^7,33^. Previous work has implicated ARC in homeostatic and heterosynaptic plasticity mechanisms ^34–36^, and our findings extend this role by identifying the P217 interaction interface as a critical determinant of learning-induced recalibration of synaptic responsiveness. Thus, ARC-dependent protein complexes may function not only to support immediate plasticity but also to establish the future plastic potential of neuronal circuits. Because metaplasticity determines how prior experience influences future synaptic modifications, disruption of this process may contribute directly to the impaired memory consolidation observed in ARC^P217F^ mice.

An unexpected finding of the present study was that ARC^P217F^ mice exhibited elevated hippocampal ARC protein levels despite impaired memory formation and synaptic plasticity. At first glance, this observation appears paradoxical because ARC induction is generally associated with successful memory consolidation ^15,22^. However, our findings indicate that ARC abundance alone is insufficient to support memory-related plasticity. Despite increased ARC levels, the P217F mutation abolished interactions with multiple postsynaptic proteins, including glutamate receptor subunits, PSD-95, and CaMKIIα. These results suggest that the functional consequences of ARC expression depend critically on its incorporation into synaptic complexes rather than on protein abundance per se. One possibility is that disruption of the peptide-binding pocket impairs the normal recruitment or turnover of ARC-associated complexes, leading to compensatory accumulation of ARC protein. Alternatively, elevated ARC levels may reflect a homeostatic response to impaired synaptic signaling. Regardless of the underlying mechanism, the dissociation between ARC abundance and behavioral outcome demonstrates that ARC-mediated protein interactions, rather than ARC expression alone, are the critical determinants of learning-induced plasticity and memory consolidation.

Several observations suggest that the ARC^P217F^ mutation represents a separation-of-function model for ARC signaling. Unlike Arc knockout mice, which exhibit broad impairments in synaptic and behavioral plasticity ^22,34^, ARC^P217F^ mice retain normal basal transmission and canonical forms of LTP and LTD while selectively lacking experience-dependent adaptations. This distinction provides important mechanistic insight into the modular organization of ARC function and indicates that interactions mediated by the N-lobe peptide-binding pocket are specifically required for learning-associated circuit remodeling.

Interestingly, the behavioral phenotype was more pronounced in males than females. Male ARC^P217F^ mice exhibited significantly impaired long-term memory and altered extinction dynamics, whereas females showed weaker or nonsignificant deficits. Sex-dependent differences in ARC signaling, stress responsivity, or fear circuitry engagement may contribute to this divergence. Hormonal modulation of glutamatergic signaling and synaptic plasticity has been shown to influence contextual fear learning, and estrogen-related compensatory mechanisms may partially preserve memory performance in females. Although the present study was not powered to mechanistically dissect sex differences, these findings highlight the importance of considering sex as a biological variable in studies of ARC-dependent plasticity.

Several limitations should be acknowledged. Although multiple ARC interactions were disrupted by the mutation, the contribution of individual binding partners remains unresolved. In addition, our electrophysiological analyses focused primarily on the CA3–CA1 pathway, and c-Fos mapping does not directly measure synaptic connectivity or ensemble dynamics. Finally, the mechanisms underlying the observed sex differences require further investigation.

In summary, our findings demonstrate that P217-dependent ARC interactions are dispensable for basal synaptic transmission and canonical hippocampal LTP and LTD, yet are essential for learning-induced synaptic strengthening, metaplasticity, hippocampal recruitment, large-scale network reorganization, and long-term memory formation. These results identify the ARC peptide-binding pocket as a critical molecular interface that couples neuronal activity to adaptive circuit remodeling and memory consolidation. Notably, these deficits emerged despite elevated ARC protein levels, indicating that ARC-dependent memory processes rely on the assembly of functional signaling complexes rather than on ARC abundance alone. Thus, the ARC^P217F^ mutation uncouples ARC expression from ARC function and dissociates learning-induced plasticity from canonical forms of hippocampal synaptic plasticity, revealing a previously unrecognized role for ARC protein interactions in coordinating the synaptic and network adaptations that support long-term memory.

## ACKNOWLEDGEMENTS

Open field and elevated plus maze tests were performed by the Laboratory of Behavioral Methods which serves as an animal behavioral core facility at the Nencki Institute of Experimental Biology. Confocal imaging was performed at the Laboratory of Imaging Tissue Structure and Function, which serves as an imaging core facility at the Nencki Institute of Experimental Biology and is part of the infrastructure of the Polish Euro-BioImaging Node. Polish Node is supported by the project co-financed by the Minister of Education and Science based on contract No 2022/WK/05 (Polish Euro-BioImaging Node “Advanced Light Microscopy Node Poland”)”

## AUTHOR CONTRIBUTIONS

AS, AP, MP, and TW performed experiments. AS, AP, MP, MG, and GYU analyzed the data. AS, TW, and KR designed the experiments. AS and KR supervised the studies. AS and KR wrote the manuscript with input from all authors. All authors contributed to data interpretation and a critical review of the final version of the manuscript.

## MATERIAL AVAILABILITY

All unique/stable reagents generated in this study are available from the lead contacts without restriction.

## DATA AND CODE AVAILABILITY

All data and codes reported in this paper will be shared by the lead contacts upon request.

Any additional information required to reanalyze the data reported in this paper is available from the lead contact upon request.

## MATERIAL AND METHODS

### Mice

The ARC^P217F^ knock-in mouse line was generated using CRISPR/Cas9 on a C57BL/6JRj background at the International Institute of Molecular and Cell Biology (Warsaw, Poland). Knock-in mice carry a CCA-to-TTC substitution at positions c.649–651 of the Arc coding sequence, resulting in a Pro217Phe mutation (Figure 1a). Two additional silent mutations were introduced to disrupt the PAM sequence and create an EcoRI restriction site for genotyping. Mice were bred and PCR-genotyped at the Nencki Institute animal facility using the following primers: forward, GAGGGAGGTCTTCTACCGTC; reverse, CCACATACAGTGTCTGGTACA.

Animals were housed under a 12 h light/dark cycle with ad libitum access to food and water. Mice (3–6 months old) were randomly assigned to experimental groups. All procedures were approved by the 1st Local Ethical Committee in Warsaw, Poland (117/2016, 421/2017, 884/2019) and complied with Polish regulations for animal research.

### Contextual fear conditioning (CFC)

Fear conditioning was performed in sound-attenuating chambers (Med Associates). Mice were habituated to the testing room for at least 30 min before training. After a 148-s baseline period, animals received three footshocks (0.7 mA, 2 s) separated by 90-s intervals and were returned to their home cages 30 s after the final shock. Behavior was recorded and automatically scored using VideoFreeze software (Med Associates).

Short-term memory (STM) was assessed 1 h later by re-exposing mice to the conditioning chamber for 5 min without shock presentation. Long-term memory and extinction were assessed during daily 15-min re-exposures over the following 3 days. Learning and memory were quantified as the percentage of time spent freezing, defined as the absence of movement except for respiration. Within-session learning was assessed by comparing freezing during the baseline and post-shock periods of the training session. Long-term memory was evaluated by comparing freezing during the baseline period with freezing during the first 5 min of the first extinction session. Extinction was assessed from freezing levels during the first 5 min of each extinction session.

### Open field and elevated plus maze

The open field (OF) test was used to assess locomotor activity and anxiety-like behavior. Mice were placed in the center of a 64 × 64 × 32 cm arena and allowed to explore freely for 20 min. Behavior was recorded and analyzed using EthoVision XT15 (Noldus) to determine total distance traveled, velocity, and time spent in the center. The arena was cleaned with 70% ethanol between trials.

Anxiety-like behavior was further assessed in the elevated plus maze (EPM), consisting of two open arms (30 × 5 cm) and two closed arms (30 × 5 × 15 cm) elevated 50 cm above the floor. Mice were placed in the center facing an open arm and allowed to explore for 5 min. Behavior was recorded and analyzed using EthoVision XT15 to determine time spent in the open arms, closed arms, and center.

### Immunofluorescent staining

Mice were anesthetized and transcardially perfused with filtered PBS (Sigma-Aldrich), followed by filtered 4% PFA (Sigma-Aldrich) in PBS. Brains were post-fixed overnight in the same fixative and then transferred to 30% sucrose in PBS for 72 hours. Coronal brain sections (40 µm) were prepared using a cryostat (Leica CM1950, Leica Biosystems) and stored at −20 °C in antifreeze buffer [PBS, 20% sucrose (Sigma–Aldrich), 15% ethylene glycol (Sigma–Aldrich), and 0.05% NaN₃ (Sigma–Aldrich)].

Prior to immunostaining, sections were washed in PBS (3 × 6 min) to remove the antifreeze buffer and then incubated for 1 hour at room temperature in blocking buffer containing 5% normal donkey serum (NDS; Jackson ImmunoReseARCh, #017-000-121) and 0.3% Triton X-100 in PBS (PBST). Sections were subsequently incubated overnight at 4 °C with the primary antibody against c-Fos (Synaptic Systems, #226 003; diluted 1:1000 in PBST containing 5% NDS). The following day, sections were washed in 0.3% PBST (3 × 6 min) and incubated with the appropriate secondary antibody (Invitrogen, Alexa Fluor 488, #A21206). Sections were then washed in PBS (3 × 6 min), mounted onto microscope slides, and coverslipped with DAPI-containing mounting medium (Invitrogen, Fluoromount-G, #00-4959-52). Fluorescent images of whole brain sections were acquired using a fully automated wide-field fluorescence microscope (Olympus VS110) with a 10× objective. All images for a given immunostaining were acquired using identical imaging parameters.

#### Image analysis

For image analysis, brain sections were selected along the anterior−posterior axis for each region (*n* = 3–5 sections, per region per animal). The microscopic images were first aligned with brain atlas to recognize medial prefrontal cortex areas (ILA, PL, ACA) (anterior-posterior coordination: 2→1.3, relative to bregma,^37^ and amygdala subnuclei (BLA, LA, CEAc, CEAl, CEAm, BMA, MEA, COA) (anterior-posterior coordination:-1→-1.6, relative to bregma). The subregions of the hippocampus (pyramidal layers of the CA1, CA3, DG) were manually defined (anterior-posterior coordination: dorsal:-1.5→-2.2 and ventral hippocampus:-2.8→-3.6, relative to bregma). Atlas alignment was performed using ABBA workflow ^38^ and then aligned brain sections were transferred to QuPath software for calculation of c-Fos positive cells density. All setting parameters of QuPath were the same across c-Fos analysis for all sections from different experimental groups relative to each analyzed region(parameters for analysis of mPFC, minimum area: 25 μm^2^, maximum area: 140 μm^2^, intensity detection threshold: 115; amygdala nuclei, minimum area: 20 μm^2^, maximum area: 150 μm^2^, intensity detection threshold: 100; hippocampus: minimum area: 25 μm^2^, maximum area: 140 μm^2^, intensity detection threshold: 120).

### Network analysis of c-Fos co-activation patterns

c-Fos expression data were analyzed using graph-theoretical approaches ^39^ implemented in Python 3.11. Custom scripts were used for preprocessing, network construction, statistical analysis, and visualization.

#### Correlation analysis

Pairwise Spearman correlations were calculated between all brain regions within each experimental group using c-Fos activity matrices. Corresponding p-values were computed to assess statistical significance.

#### Functional network construction

Brain regions were represented as nodes and significant correlations as edges. Networks were generated using a threshold of |rs| ≥ 0.6 and P < 0.05 to exclude weak correlations.

#### Community detection

Network communities were identified using the greedy modularity optimization algorithm ^40^. Modularity was calculated as described previously ^41^.

#### Network metrics

The following graph-theoretical measures were computed: mean degree, mean betweenness centrality, global clustering coefficient, global efficiency, and modularity ^39^. *Bootstrap analysis.* To compare network properties between ARC^WT^ and ARC^P217F^ mice, bootstrap resampling was performed independently for each experimental condition. For each of 1,000 iterations, datasets were resampled with replacement, and networks and graph metrics were recalculated. Bootstrap distributions were compared using two-sided Mann–Whitney U tests for each metric and behavioral condition.

### Acute brain slices and electrophysiology

Extracellular field potential recordings were used to assess input-output (I/O) relationships, paired-pulse ratio (PPR), and synaptic plasticity in the dorsal CA1 (dCA1) region of acute hippocampal slices. Mice were anesthetized with isoflurane and decapitated, and brains were rapidly transferred into ice-cold cutting artificial cerebrospinal fluid (ACSF) containing (in mM): 87 NaCl, 2.5 KCl, 1.25 NaH_2_PO_4_, 25 NaHCO_3_, 0.5 CaCl_2_, 7 MgSO_4_, 20 D-glucose, and 75 sucrose, continuously oxygenated with carbogen (95% O_2_/5% CO_2_). Coronal or sagittal hippocampal slices (350 μm) were prepared using a vibratome (Leica VT1000S), incubated for 15 min at 32°C in cutting ACSF, and then allowed to recover for at least 60 min at room temperature in recording ACSF containing (in mM): 125 NaCl, 2.5 KCl, 1.25 NaH2PO4, 25 NaHCO_3_, 2.5 CaCl_2_, 1.5 MgSO_4_, and 20 D-glucose.

Recordings were performed in a submerged chamber perfused with oxygenated recording ACSF at room temperature. Synaptic responses were evoked by stimulating Schaffer collateral fibers with a concentric bipolar electrode (FHC) at 0.066 Hz (0.3 ms pulse duration). Recording electrodes (1–4 MΩ), filled with ACSF, were positioned in the stratum radiatum of dCA1. Signals were acquired using a MultiClamp 700B amplifier, Digidata 1550B digitizer, and Clampex 10.7 software (Molecular Devices). I/O curves were generated by increasing stimulation intensity from 0 to 300 μA in 25 μA increments. PPR was measured using two stimuli separated by a 25-ms interstimulus interval. fEPSP amplitudes were analyzed using Clampfit 11.1.

For long-term potentiation (LTP) induced by high-frequency stimulation (HFS), stable baseline responses were recorded for 20 min, followed by LTP induction using four 100-Hz trains (100 Hz X 4) and an additional 90 min of recording. LTP induced by a theta-burst stimulation (TBS) protocol consisted of ten trains delivered at 10 s intertrain intervals. Each train comprised four bursts at 5 Hz, with each burst containing four stimuli delivered at 100 Hz. Metabotropic glutamate receptor (mGluR)-dependent long-term depression (LTD) was induced either pharmacologically or through synaptic stimulation. Pharmacologically induced LTD was elicited using DHPG (100 μM, 10 min; Bio-Techne) following a 20-min baseline recording, with responses monitored for an additional 50 min. Synaptically induced LTD was elicited using a paired-pulse low-frequency stimulation (PP-LFS) protocol (1 Hz, 15 min; 50-ms interstimulus interval) following a 20-min baseline recording. Responses were then monitored for an additional 50 min after stimulation. To assess metaplasticity through depotentiation, stable baseline responses were recorded for 20 min, followed by 10 min of LTP induction using the HFS protocol. This was immediately followed by 15 min of the same PP-LFS protocol used to induce LTD, after which synaptic responses were monitored for an additional 60 min. Depotentiation was quantified as the ratio of the mean synaptic response during the final 10 min of the LTD recording period to the mean response during the 10-min period following LTP induction.

### Co-immunoprecipitation and immunoblot

The coimmunoprecipitation (co-IP) was used to isolate ARC and interacting proteins. Briefly, ARC^WT^, ARC^P217F^ and ARC KO mice were decapitated under isoflurane anesthesia 15 min after CFC. Hippocampi were dissected and homogenized in ice-cold RIPA buffer (Pierce) supplemented with complete Protease Inhibitor Cocktail (Roche) and centrifuged at 12000 x g. Protein extraction conditions were optimized in preliminary experiments to preserve ARC-containing complexes. BCA kit (Pierce) was used to estimate protein concentrations in the supernatants. From each sample, 800 μg (500 μl) of protein was dedicated for co-IP. Additionally 200 μg of protein from each of the four ARC^WT^ samples were pooled together to form a control sample used for immunoprecipitation with normal guinea pig control, non-immune IgG (Sino Biological) to control for unspecific signal (negative control).l. All samples were pre-cleared by incubation with 20 μl of Dynabeads Protein G (Invitrogen) and 4 μg of normal guinea pig control IgG for 1 hour at 4°C on a rotator. Next, the pre-cleared supernatants were transferred to new tubes for immunoprecipitation with 4 μg of guinea pig anti-ARC antibody (SYSY, 156005) or normal guinea pig control IgG as a negative control and incubated overnight at 4°C on the rotator. The following day the samples were supplemented with 25 μl of pre-washed Dynabeads slurry and continued incubation for another day. After magnetic separation, the beads were washed five times with ice-cold TBST (Tris-buffered saline with 0.05% Tween 20), resuspended in 60 μl of Laemmli buffer supplemented with 1% 2-mercaptoethanol and incubated at 70°C for 10 minutes with constant agitation. For further analysis by SDS-PAGE and immunoblot, 20 μl of each sample were loaded onto polyacrylamide gels and electrophoresed. Next, the proteins were transferred to PVDF membranes (Bio-rad). Membranes were blocked with 5% non-fat dry milk in TBST (Tris-buffered saline containing 0.1% Tween-20) for 1 hour at room temperature, then incubated overnight at 4°C with primary antibodies. The next day, membranes were washed with TBST 0.1% and subsequently incubated with secondary antibodies for 2 hours at room temperature. Antibodies used for protein detection were as follows: anti-ARC (SYSY, 156003, 1:1000), anti-GAPDH (Merck, MAB374, 1:5000), anti-GluN2A (Alomone Labs, AGC-002, 1:500), anti-GluN2B (Invitrogen, 71-8600, 1:1000), anti-GluA1 (Proteintech, PT 67642-1, 1:10000), anti-PSD-95 (Abcam, ab18258, 1:2500), anti-CaMKIIα (Invitrogen, MA1-048, 1:1000), anti-mouse IgG HRP conjugate (Bio-Rad,1706516, 1:3000), anti-rabbit IgG HRP conjugate (Novus, NB7379, 1:7000), anti-guinea pig IgG HRP conjugate (Invitrogen, A18775, 1:5000). Chemiluminescence signals were detected with the ChemiDoc MP Imaging system (Bio-Rad) using the Clarity Western ECL substrate (Bio-Rad).

Protein bands signal intensities were quantified using Image Lab software (Bio-Rad). ARC KO mice samples and control IgG IP results were not quantified and served as qualitative controls.

### Statistical analysis

The experimental unit was the individual animal. For electrophysiological and c-Fos analyses, measurements from multiple sections or slices were averaged per animal before statistical testing. Data were tested for normality (Shapiro–Wilk) and homogeneity of variance (Brown–Forsythe). Parametric data are presented as mean ± SEM and were analyzed using Student’s *t*-test or two-way ANOVA followed by Šídák’s, Tukey’s, or planned LSD post hoc tests. Nonparametric data are presented as median ± IQR and were analyzed using Mann–Whitney tests with Holm–Šídák correction for multiple comparisons. Statistical tests are indicated in the figure legends, and all analyses were two-sided.

Animals were excluded only in cases of technical failure (e.g., unsuccessful perfusion, poor tissue quality, or unstable electrophysiological recordings). Experimenters were blinded to genotype during behavioral testing, image analysis, and electrophysiological recordings. Sample sizes were based on previous studies using similar behavioral, electrophysiological, and immunohistochemical endpoints. Statistical analyses were performed using GraphPad Prism 9.3.1, and significance was set at P < 0.05.

## SUPPLEMENTARY DATA

**Figure S1, related to figure 1.**
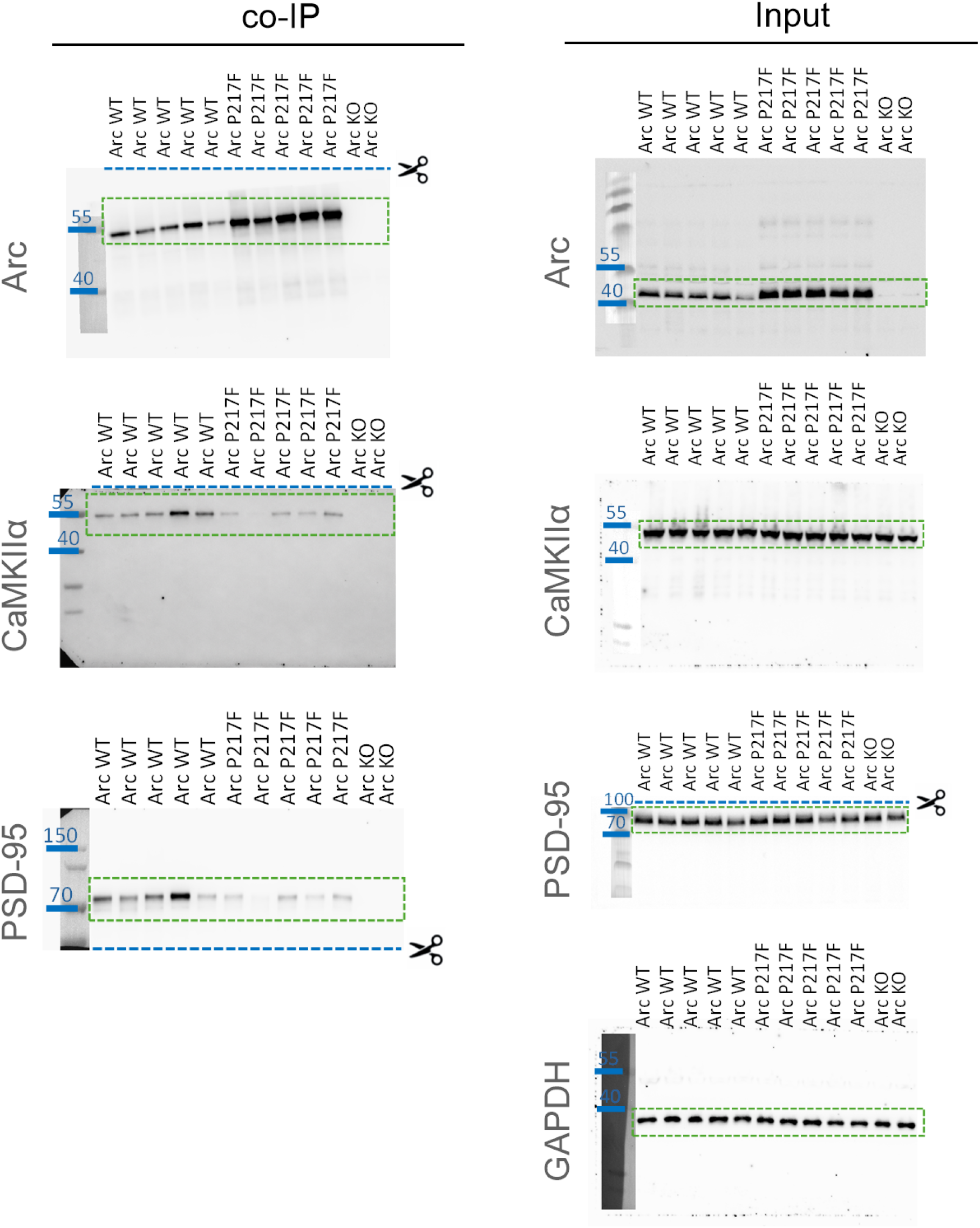
Left panel: Immunoblots of ARC, CaMKIIα, and PSD-95 co-immunoprecipitated with ARC from naïve mouse hippocampal lysates (ARC^WT^, n = 5; ARC^P217F^, n = 5). ArcKO samples (n = 2) were used as negative control. Right panel: Immunoblots of ARC, CaMKIIα, PSD-95, and GAPDH in input samples used for immunoprecipitation with anti-ARC antibody.

**Figure S2, related to figure 3.**
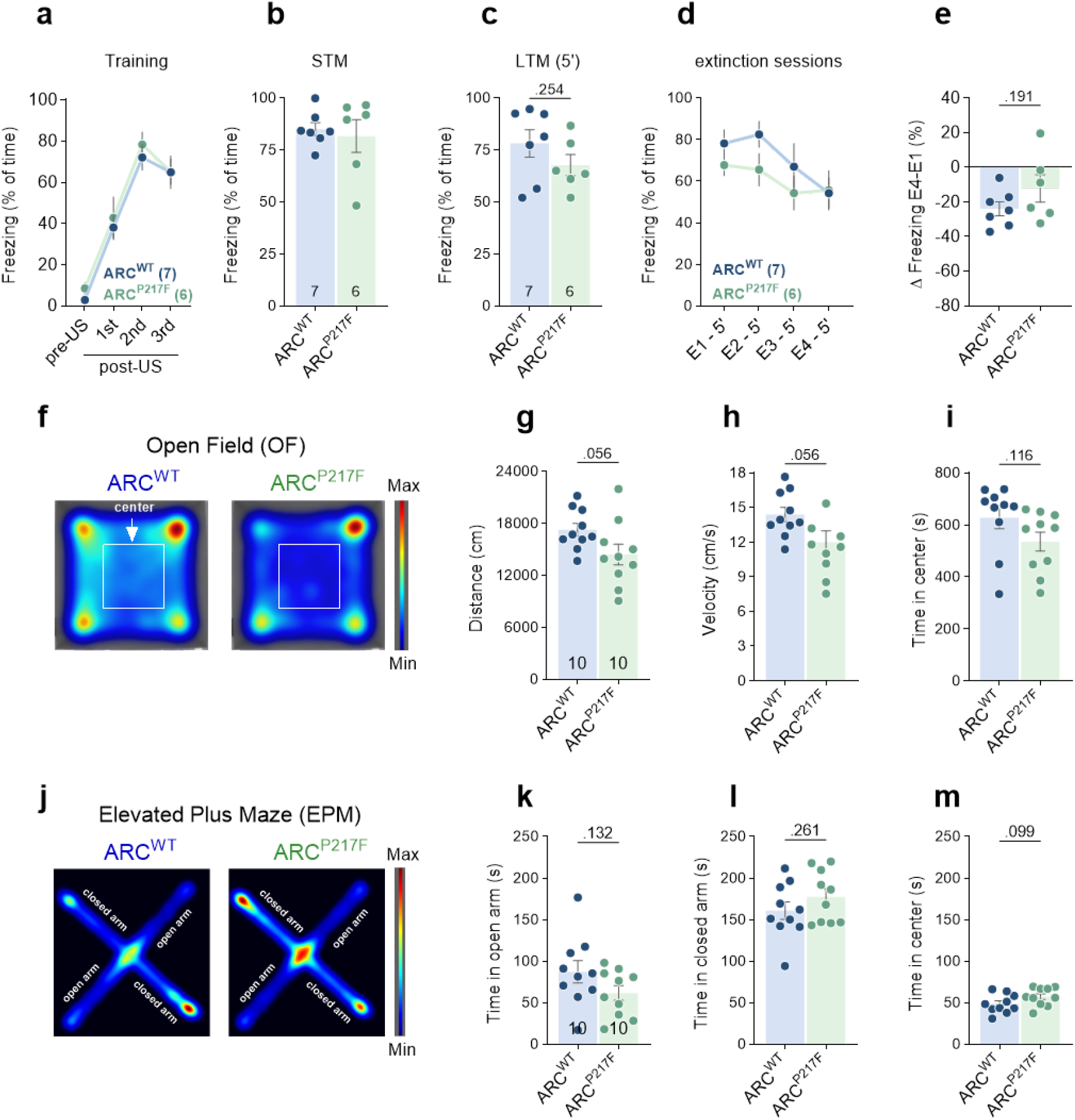
ARC^P217F^ female mice do not exihibit significant impairment in long-term contextual fear memory, locomotor activity or anxiety-like behavior. (a-e) Summary of data of freezing levels during CFC (before US and after 1st, 2nd, and 3rd US) (a), STM test (b), LTM test (c), the first 5 minutes of extinction sessions (E1-E4) (d), and difference in extinction levels between E1 and E4 (e). ARC^P217F^ female mice (*n* = 6) show no significant differences in freezing levels in all tests compared with ARC^WT^ mice (*n* = 7). **(f-m)** ARC^P217F^ (*n* = 10) and ARC^WT^ female mice (*n* = 10) underwent EPM and OF tests. **(f)** Heatmaps representing time spent in the OF arena, red = more time, blue = less time. **(g-i)** Summary of data analysis for the OF behaviors show no significant differences (t-test). **(j)** Heatmaps showing time spent per zone of the EPM. **(k-m)** Summary of data analysis for the EPM behaviors (t-test). Data are presented as mean ± S.E.M.

**Figure S3, related to figure 3.**
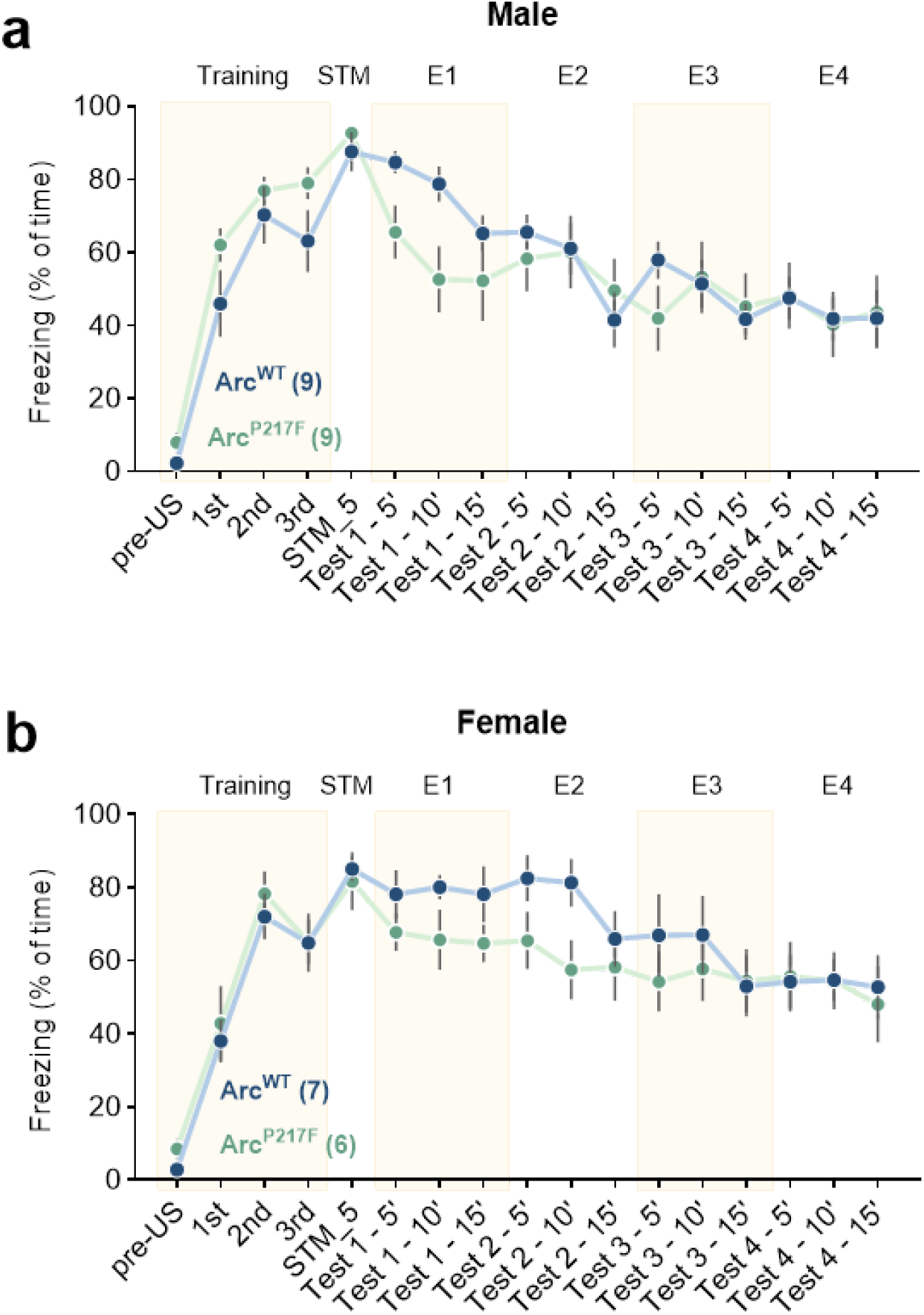
Contextual fear conditioning (CFC) training and tests in consecutive days. Data show freezing levels (% of time) in males (a) and females (b) subjected to fear conditioning with three foot-shock presentations. One hour later, mice were tested for short-term memory (STM) by re-exposure to the context without foot shocks. Long-term memory (LTM) was assessed over four consecutive days by placing the mice in the context without foot-shock for 15 minutes each day. Numbers in parentheses next to each genotype indicate the number of mice used in the experiment.

**Figure S4, related to figure 4.**
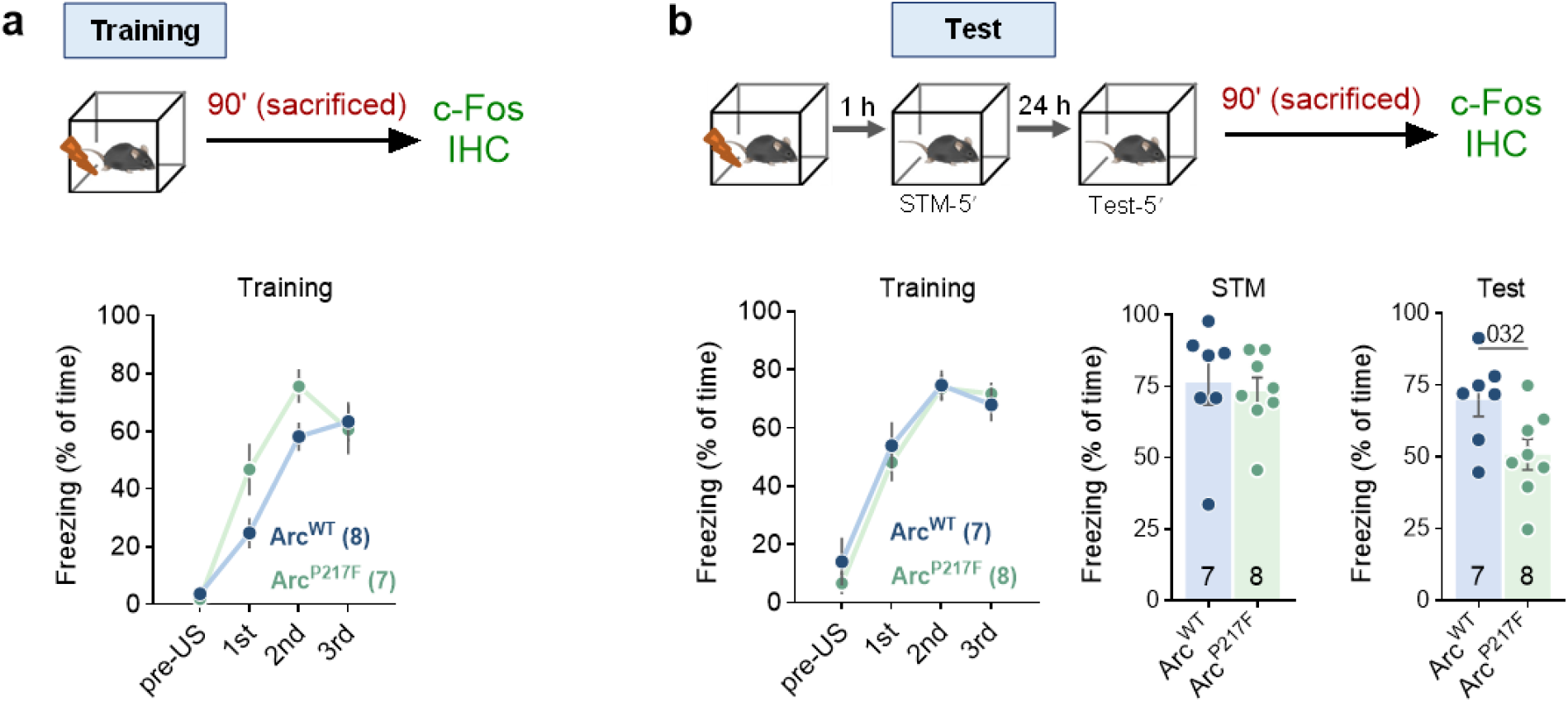
Freezing levels of ARC^WT^ and ARC^P217F^ mice sacrificed for c-Fos immunostaining. (a) Data show freezing levels during fear conditioning in mice sacrificed 90 minutes after training. (b) Data show freezing levels during STM and LTM tests in mice sacrificed 90 minutes after a 5-minute LTM test. Numbers in parentheses next to each genotype or within each bar indicate the number of mice used in the experiment.

**Figure S5, related to figure 4.**
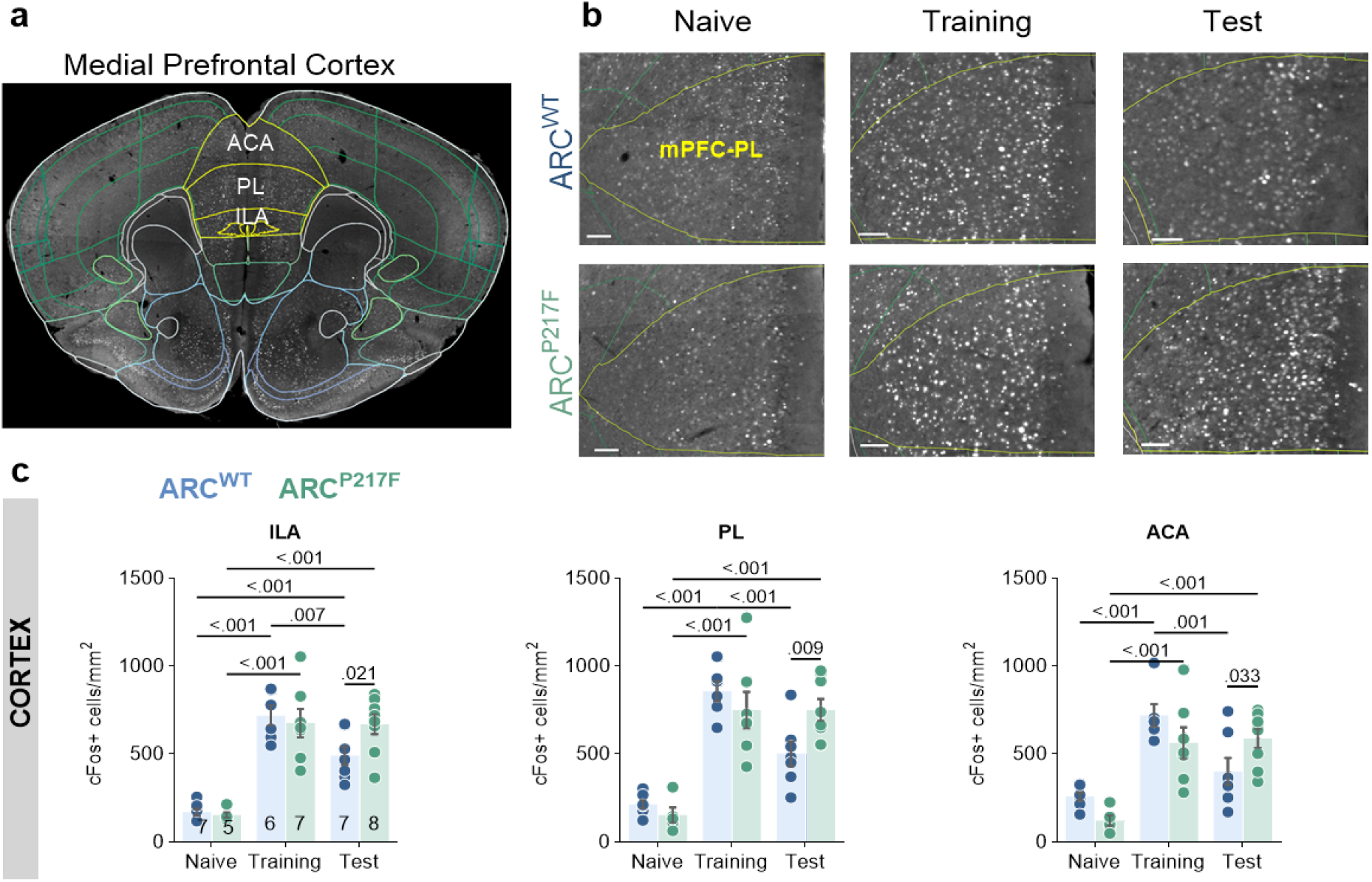
ARC^P217F^ mutation alters training-induced c-Fos expression in the medial prefrontal cortex. (a) Representative microphotograph of a brain slice showing the analyzed medial prefrontal cortex (mPFC) regions, including ACA, PL, and ILA. (b) Higher-magnification images of the mPFC–PL region showing c-Fos staining in naïve, training, and test groups from ARC^WT^ and ARC^P217F^ mice. **(c)** Data analyzed from three main subregions of the mPFC including the ILA, PL, ACA show significant increase of c-Fos-positive cells after recall test in ARC^P217F^ compared with ARC^WT^ mice (two-way ANOVA with Fisher’s LSD test for planned comparisons, mPFC-ILA: effect of training: F(2, 34) = 47.4, *P* < 0.001, genotype: F(1, 34) = 0.776, *P* = 0.385, interaction: F(2, 34) = 2.50, *P* = 0.097; mPFC-PL: effect of training: F(2, 34) = 41.0, *P* < 0.001, genotype: F(1, 34) = 0.222, *P* = 0.641, interaction: F(2, 34) = 4.34, *P* = 0.021; mPFC-ACA: effect of training: F(2, 34) = 24.2, *P* < 0.001, genotype: F(1, 34) = 0.455, *P* = 0.505, interaction: F(2, 34) = 4.91, *P* = 0.013). Data are presented as mean ± S.E.M. The number of mice used for each brain region analysis is indicated at the bottom of the first related graph bar. mPFC-ILA: medial Prefrontal Cortex-Infralimbic Area, PL: Prelimbic, ACA: Anterior Cingulate Area.

**Figure S6, related to figure 4.**
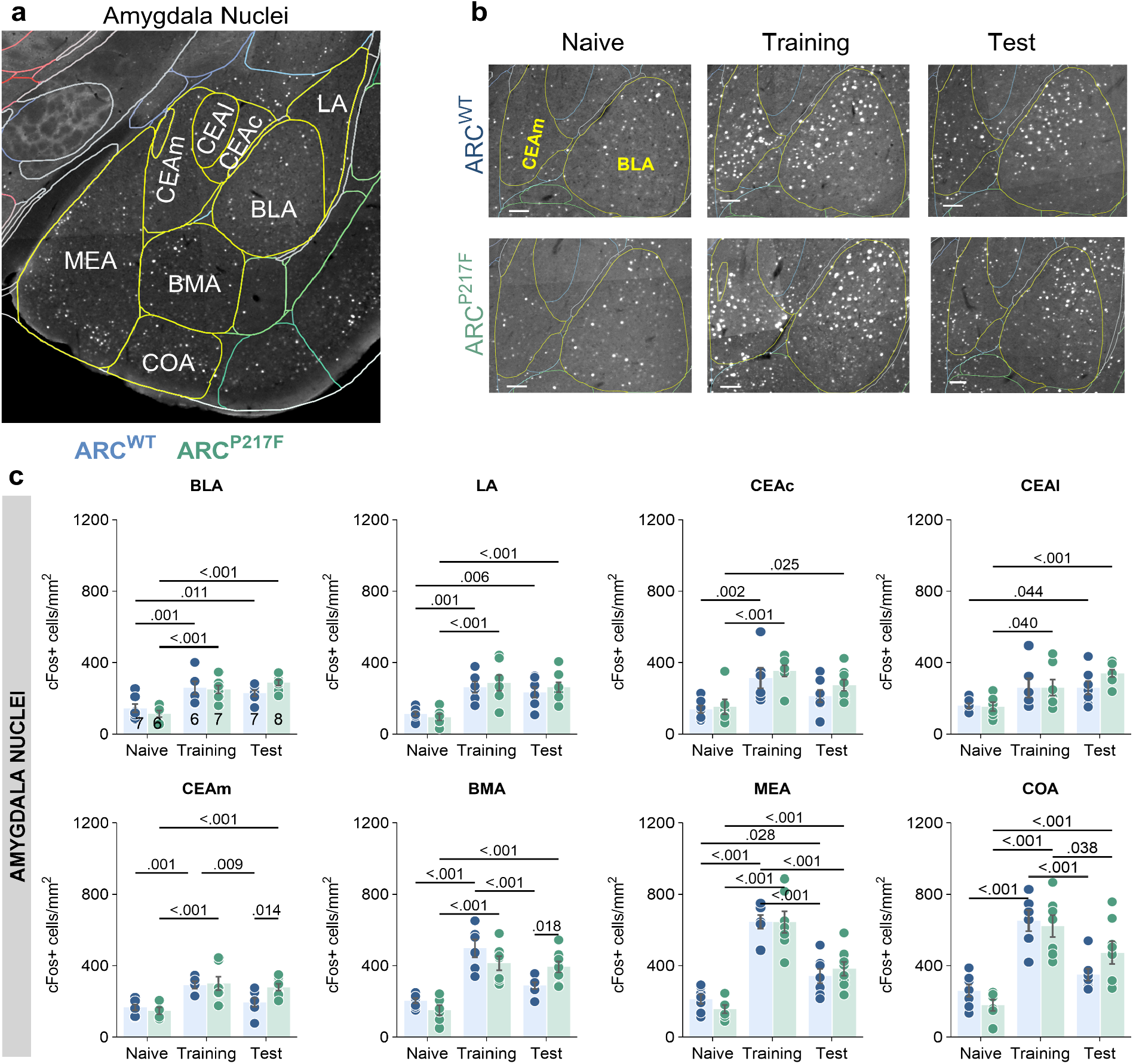
ARC^P217F^ mutation alters training-induced c-Fos expression in the amygdala nuclei. **(a)** Representative microphotograph of amygdala nuclei, including LA, BLA, CEA, MEA, BMA, and COA, stained for c-Fos. **(b)** Higher-magnification images of c-Fos staining in the BLA and CEA nuclei of experimental groups from ARC^WT^ and ARC^P217F^ mice. **(c)** Data calculated from the amygdala nuclei indicate a significant decrease in c-Fos-positive cells in CEAm **(p)** and BMA **(q)** of ARC^P217F^ compared with ARC^WT^ mice (two-way ANOVA with Fisher’s LSD test for planned comparisons, CEAm: effect of training: F(2, 35) = 15.7, *P* < 0.001, genotype: F(1, 35) = 1.55 *P* = 0.222, interaction: F(2, 35) = 2.58, *P* = 0.090; BMA: effect of training: F(2, 35) = 37.7, *P* < 0.001, genotype: F(1, 35) = 0.167, *P* = 0.685, interaction: F(2, 35) = 5.37, *P* = 0.009). Data are presented as mean ± S.E.M. The number of mice used for each brain region analysis is indicated at the bottom of the first related graph bar. BLA: Basolateral Amygdala, LA: Lateral Amygdala, CEAc: Central Amygdala, capsular part, CEAl: Central Amygdala, lateral part, CEAm: Central Amygdala, medial part, BMA: Basomedial Amygdala, MEA: Medial Amygdala, COA: Cortical Amygdala.

**Figure S7, related to figure 6.**
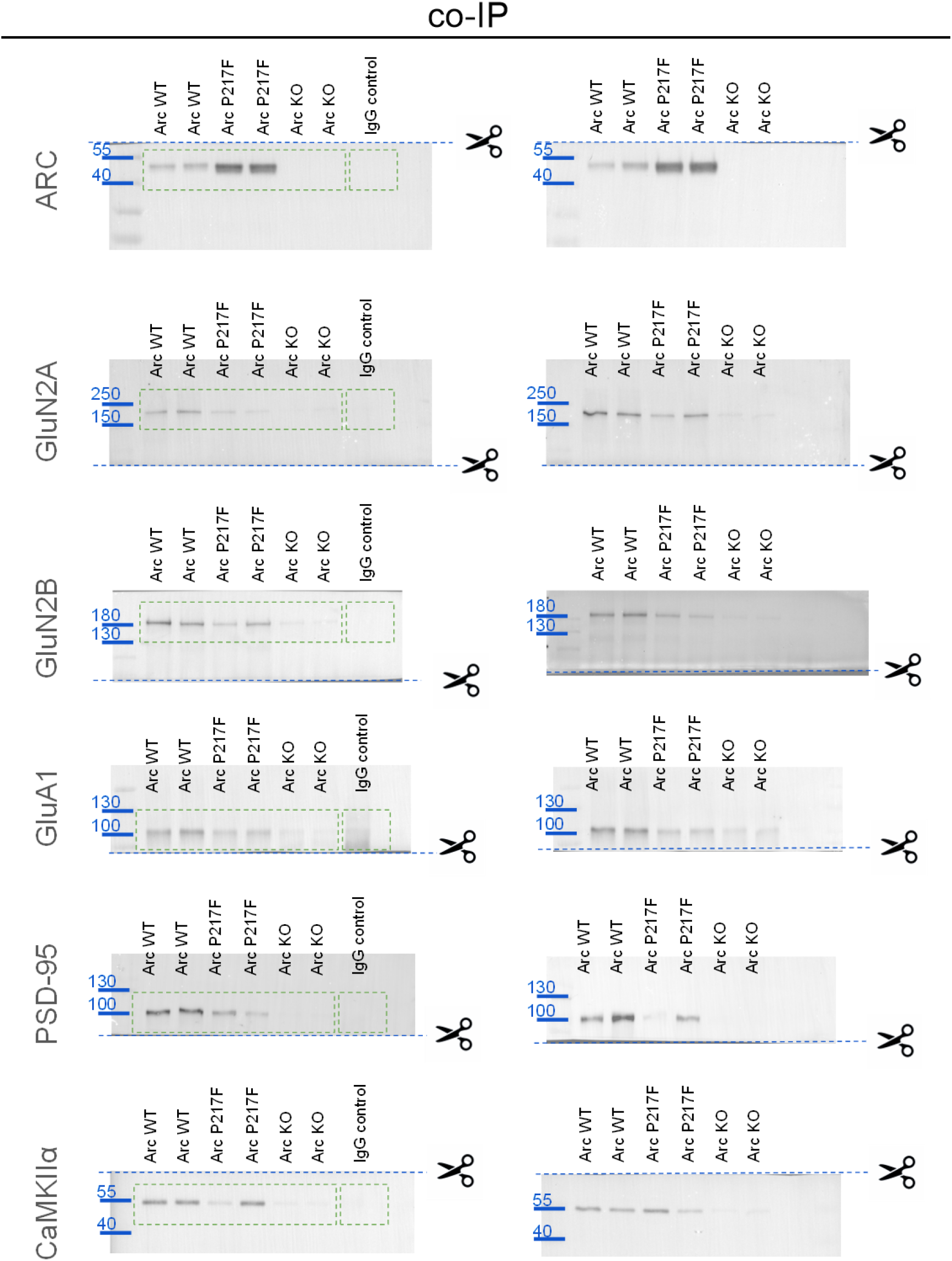
Immunoblots of ARC, GluN2A, GluN2B, GluA1, PSD-95, and CaMKIIα co-immunoprecipitated with ARC from mouse hippocampal lysates (ARC^WT^, n = 4; ARC^P217F^, n = 4). ArcKO samples (n = 4) and IgG were used as negative controls.

**Figure S8, related to figure 6.**
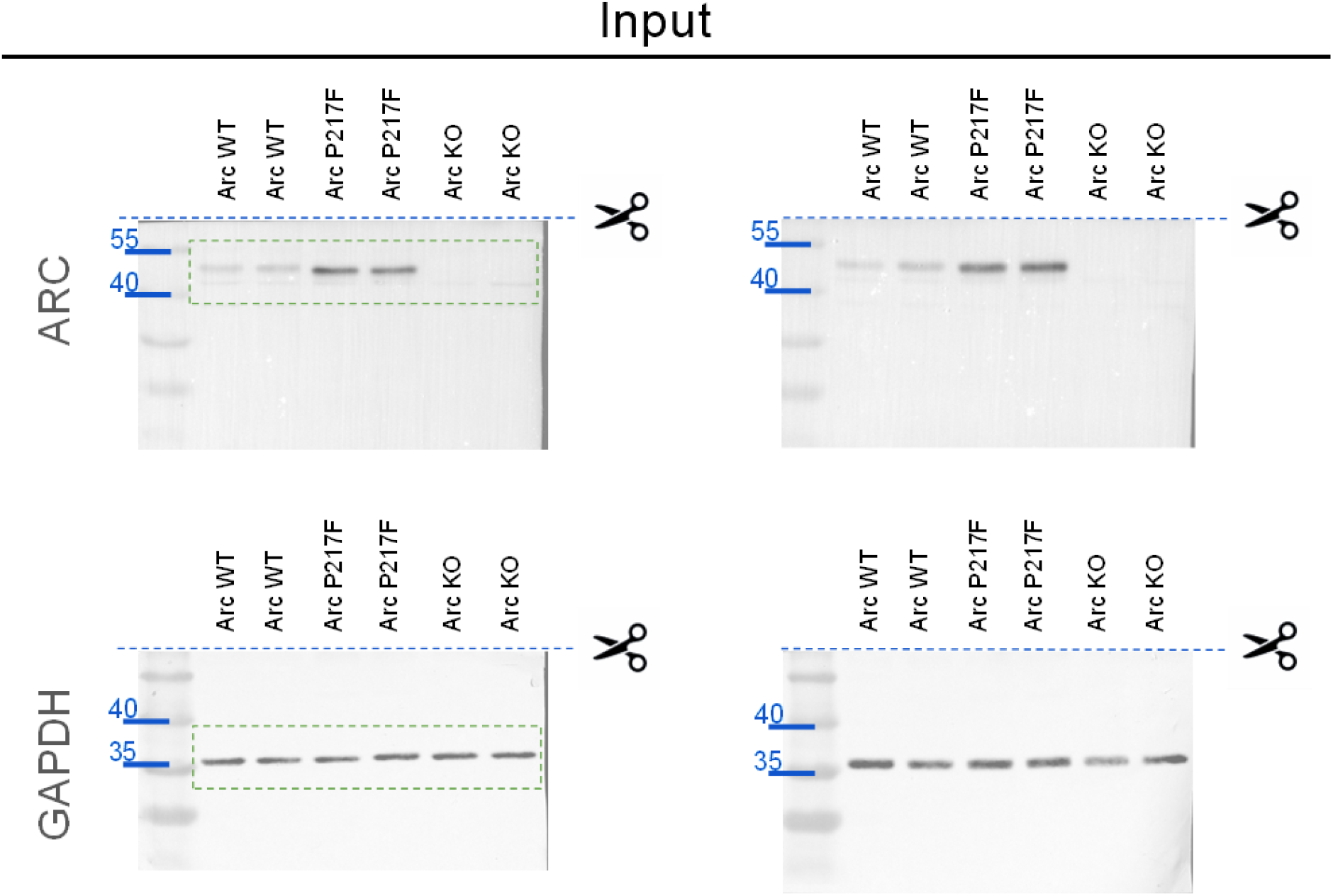
Immunoblots of ARC and GAPDH in input samples from all groups (ARC^WT^, n = 4; ARC^P217F^, n = 4; ArcKO, n = 4) used for immunoprecipitation with anti-ARC antibody or IgG as a negative control.

**Figure S9, related to figure 7.**
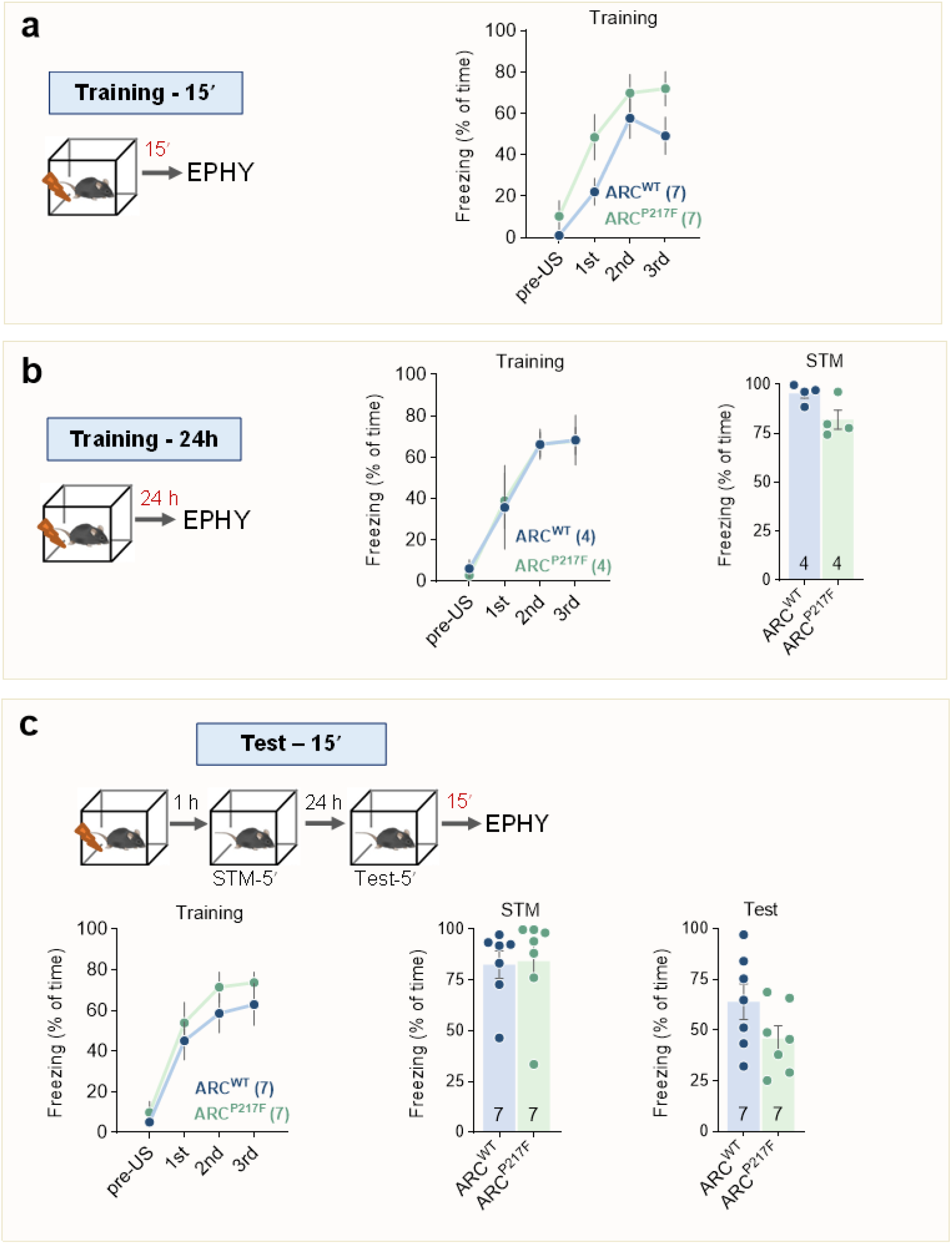
Freezing levels of mice used for fEPSP recordings in dorsal CA1. (a) Freezing levels during fear conditioning in mice sacrificed 15 minutes after training. (b) Freezing levels during training and STM in mice sacrificed 24 hours after training. (c) Freezing levels during STM and LTM tests in mice sacrificed 15 minutes after LTM test. Numbers in parentheses next to each genotype or within each bar indicate the number of mice used in the experiment.

**Figure S10, related to figure 8.**
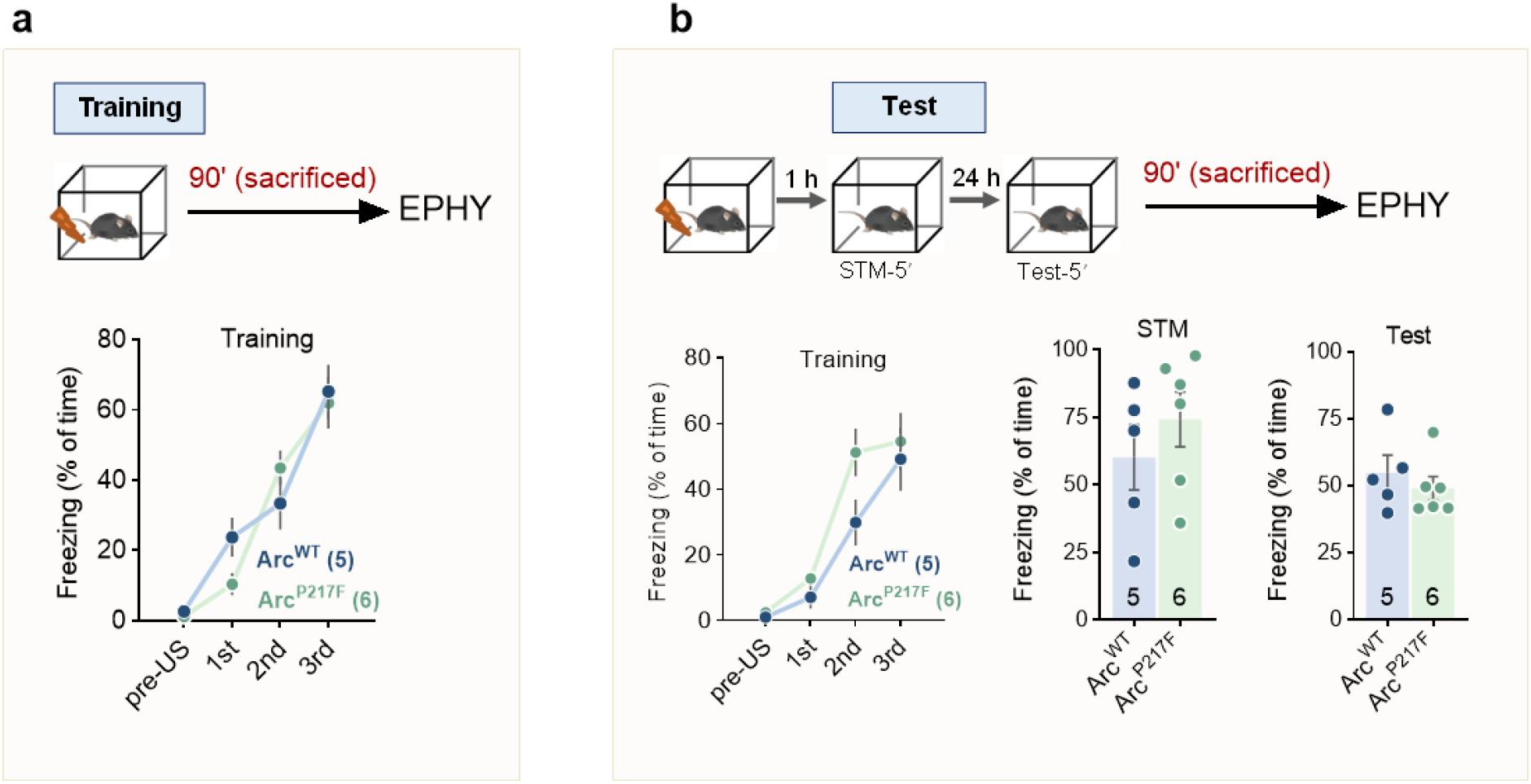
Freezing levels of mice used for fEPSP recordings to assess LTP and metaplasticity in dorsal CA1. (a) Freezing levels during fear conditioning in mice sacrificed 90 minutes after training. (b) Freezing levels during training, STM and LTM tests in mice sacrificed 90 minutes after LTM test. Numbers in parentheses next to each genotype or within each bar indicate the number of mice used in the experiment.

## REFERENCES

1. Bloomer, W.A.C., VanDongen, H.M.A., and VanDongen, A.M.J. (2008). Arc/Arg3.1 Translation Is Controlled by Convergent N-Methyl-D-aspartate and Gs-coupled Receptor Signaling Pathways*. Journal of Biological Chemistry 283, 582–592. 10.1074/jbc.M702451200.

2. Chen, T., Zhu, J., Yang, L.-K., Feng, Y., Lin, W., and Wang, Y.-H. (2017). Glutamate-induced rapid induction of Arc/Arg3.1 requires NMDA receptor-mediated phosphorylation of ERK and CREB. Neurosci Lett 661, 23–28. 10.1016/j.neulet.2017.09.024.

3. Shepherd, J.D., and Bear, M.F. (2011). New views of Arc, a master regulator of synaptic plasticity. Nat Neurosci 14, 279–284. 10.1038/nn.2708.

4. Nikolaienko, O., Patil, S., Eriksen, M.S., and Bramham, C.R. (2018). Arc protein: a flexible hub for synaptic plasticity and cognition. Semin Cell Dev Biol 77, 33–42. 10.1016/j.semcdb.2017.09.006.

5. Zhang, W., Wu, J., Ward, M.D., Yang, S., Chuang, Y.-A., Xiao, M., Li, R., Leahy, D.J., and Worley, P.F. (2015). Structural Basis of Arc Binding to Synaptic Proteins: Implications for Cognitive Disease. Neuron 86, 490–500. 10.1016/j.neuron.2015.03.030.

6. Wall, M.J., Collins, D.R., Chery, S.L., Allen, Z.D., Pastuzyn, E.D., George, A.J., Nikolova, V.D., Moy, S.S., Philpot, B.D., Shepherd, J.D., et al. (2018). The Temporal Dynamics of Arc Expression Regulate Cognitive Flexibility. Neuron 98, 1124–1132.e7. 10.1016/j.neuron.2018.05.012.

7. Yang, L., Liu, W., Shi, L., Wu, J., Zhang, W., Chuang, Y.-A., Redding-Ochoa, J., Kirkwood, A., Savonenko, A.V., and Worley, P.F. (2023). NMDA Receptor–Arc Signaling Is Required for Memory Updating and Is Disrupted in Alzheimer’s Disease. Biological Psychiatry. 10.1016/j.biopsych.2023.02.008.

8. Penrod, R.D., Kumar, J., Smith, L.N., McCalley, D., Nentwig, T., Hughes, B., Barry, G., Glover, K., Taniguchi, M., and Cowan, C.W. (2019). Activity-regulated cytoskeleton-associated protein (Arc/Arg3.1) regulates anxiety-and novelty-related behaviors. Genes Brain Behav 18, e12561. 10.1111/gbb.12561.

9. Li, Y., Pehrson, A.L., Waller, J.A., Dale, E., Sanchez, C., and Gulinello, M. (2015). A critical evaluation of the activity-regulated cytoskeleton-associated protein (Arc/Arg3.1)’s putative role in regulating dendritic plasticity, cognitive processes, and mood in animal models of depression. Front Neurosci 9, 279. 10.3389/fnins.2015.00279.

10. Managò, F., Mereu, M., Mastwal, S., Mastrogiacomo, R., Scheggia, D., Emanuele, M., De Luca, M.A., Weinberger, D.R., Wang, K.H., and Papaleo, F. (2016). Genetic disruption of Arc/Arg3.1 in mice causes alterations in dopamine and neurobehavioral phenotypes related to schizophrenia. Cell Rep 16, 2116–2128. 10.1016/j.celrep.2016.07.044.

11. Pagano, R., Salamian, A., Zielinski, J., Beroun, A., Nalberczak-Skóra, M., Skonieczna, E., Cały, A., Tay, N., Banaschewski, T., Desrivières, S., et al. (2023). Arc controls alcohol cue relapse by a central amygdala mechanism. Mol Psychiatry 28, 733–745. 10.1038/s41380-022-01849-4.

12. Mottarlini, F., Caffino, L., Fumagalli, F., Calabrese, F., and Brivio, P. (2025). NeuropsychopharmARCology: Shaping Neuroplasticity through Arc/Arg3.1 Modulation. Curr Neuropharmacol 23, 650–670. 10.2174/011570159X338335240903075655.

13. Yang, L., Liu, W., Shi, L., Wu, J., Zhang, W., Chuang, Y.-A., Redding-Ochoa, J., Kirkwood, A., Savonenko, A.V., and Worley, P.F. (2023). NMDAR-Arc signaling is required for Memory Updating and is disrupted in Alzheimer’s Disease. Biol Psychiatry 94, 706–720. 10.1016/j.biopsych.2023.02.008.

14. Tyagi, M., de Hoog, E., Grega, M., Sullivan, K.R., Walker, A.C., Chadha, R., Northrop, A., Fábián, B., Hummer, G., Fuxreiter, M., et al. (2026). Arc mediates intercellular tau transmission via extracellular vesicles. Cell, S0092-8674(26)00695-1. 10.1016/j.cell.2026.06.008.

15. Zhang, H., and Bramham, C.R. (2021). Arc/Arg3.1 function in long-term synaptic plasticity: Emerging mechanisms and unresolved issues. Eur J Neurosci 54, 6696–6712. 10.1111/ejn.14958.

16. Nair, R.R., Patil, S., Tiron, A., Kanhema, T., Panja, D., Schiro, L., Parobczak, K., Wilczynski, G., and Bramham, C.R. (2017). Dynamic Arc SUMOylation and Selective Interaction with F-Actin-Binding Protein Drebrin A in LTP Consolidation In Vivo. Front Synaptic Neurosci 9, 8. 10.3389/fnsyn.2017.00008.

17. Myrum, C., Baumann, A., Bustad, H.J., Flydal, M.I., Mariaule, V., Alvira, S., Cuéllar, J., Haavik, J., Soulé, J., Valpuesta, J.M., et al. (2015). Arc is a flexible modular protein capable of reversible self-oligomerization. Biochem J 468, 145–158. 10.1042/BJ20141446.

18. Fernández, E., Collins, M.O., Frank, R.A.W., Zhu, F., Kopanitsa, M.V., Nithianantharajah, J., Lemprière, S.A., Fricker, D., Elsegood, K.A., McLaughlin, C.L., et al. (2017). Arc Requires PSD95 for Assembly into Postsynaptic Complexes Involved with Neural Dysfunction and Intelligence. Cell Rep 21, 679–691. 10.1016/j.celrep.2017.09.045.

19. Okuno, H., Minatohara, K., and Bito, H. (2018). Inverse synaptic tagging: An inactive synapse-specific mechanism to capture activity-induced Arc/arg3.1 and to locally regulate spatial distribution of synaptic weights. Semin Cell Dev Biol 77, 43–50. 10.1016/j.semcdb.2017.09.025.

20. Lonergan, M.E., Gafford, G.M., Jarome, T.J., and Helmstetter, F.J. (2010). Time-Dependent Expression of Arc and Zif268 after Acquisition of Fear Conditioning. Neural Plast 2010, 139891. 10.1155/2010/139891.

21. Bayer, K.U., and Giese, K.P. (2025). A revised view of the role of CaMKII in learning and memory. Nat Neurosci 28, 24–34. 10.1038/s41593-024-01809-x.

22. Plath, N., Ohana, O., Dammermann, B., Errington, M.L., Schmitz, D., Gross, C., Mao, X., Engelsberg, A., Mahlke, C., Welzl, H., et al. (2006). Arc/Arg3.1 is essential for the consolidation of synaptic plasticity and memories. Neuron 52, 437–444. 10.1016/j.neuron.2006.08.024.

23. Kyrke-Smith, M., Volk, L.J., Cooke, S.F., Bear, M.F., Huganir, R.L., and Shepherd, J.D. (2021). The immediate early gene *Arc* is not required for hippocampal long-term potentiation. J. Neurosci, JN-RM-0008–20. 10.1523/JNEUROSCI.0008-20.2021.

24. Wheeler, A.L., Teixeira, C.M., Wang, A.H., Xiong, X., Kovacevic, N., Lerch, J.P., McIntosh, A.R., Parkinson, J., and Frankland, P.W. (2013). Identification of a functional connectome for long-term fear memory in mice. PLoS Comput Biol 9, e1002853. 10.1371/journal.pcbi.1002853.

25. Cho, J.-H., Rendall, S.D., and Gray, J.M. (2017). Brain-wide maps of Fos expression during fear learning and recall. Learn Mem 24, 169–181. 10.1101/lm.044446.116.

26. O’Neill, P.-K., Gordon, J.A., and Sigurdsson, T. (2013). Theta Oscillations in the Medial Prefrontal Cortex Are Modulated by Spatial Working Memory and Synchronize with the Hippocampus through Its Ventral Subregion. J Neurosci 33, 14211–14224. 10.1523/JNEUROSCI.2378-13.2013.

27. Tamura, M., Spellman, T.J., Rosen, A.M., Gogos, J.A., and Gordon, J.A. (2017). Hippocampal-prefrontal theta-gamma coupling during performance of a spatial working memory task. Nat Commun 8, 2182. 10.1038/s41467-017-02108-9.

28. Uhlhaas, P.J., and Singer, W. (2006). Neural synchrony in brain disorders: relevance for cognitive dysfunctions and pathophysiology. Neuron 52, 155–168. 10.1016/j.neuron.2006.09.020.

29. Sigurdsson, T., Stark, K.L., Karayiorgou, M., Gogos, J.A., and Gordon, J.A. (2010). Impaired hippocampal-prefrontal synchrony in a genetic mouse model of schizophrenia. Nature 464, 763–767. 10.1038/nature08855.

30. Hinault, T., Kraut, M., Bakker, A., Dagher, A., and Courtney, S.M. (2020). Disrupted Neural Synchrony Mediates the Relationship between White Matter Integrity and Cognitive Performance in Older Adults. Cereb Cortex 30, 5570–5582. 10.1093/cercor/bhaa141.

31. Haley, M., Bertrand, J., Anderson, V.T., Fuad, M., Frenguelli, B.G., Corrêa, S.A.L., and Wall, M.J. (2023). Arc expression regulates long-term potentiation magnitude and metaplasticity in area CA1 of the hippocampus in ArcKR mice. Eur J Neurosci. 10.1111/ejn.16172.

32. Haley, M., Bertrand, J., Anderson, V.T., Fuad, M., Frenguelli, B.G., Corrêa, S.A.L., and Wall, M.J. (2023). Arc expression regulates long-term potentiation magnitude and metaplasticity in area CA1 of the hippocampus in ArcKR mice. European Journal of Neuroscience 58, 4166–4180. 10.1111/ejn.16172.

33. Abraham, W.C. (2008). Metaplasticity: tuning synapses and networks for plasticity. Nat Rev Neurosci 9, 387. 10.1038/nrn2356.

34. Shepherd, J.D., Rumbaugh, G., Wu, J., Chowdhury, S., Plath, N., Kuhl, D., Huganir, R.L., and Worley, P.F. (2006). Arc/Arg3.1 mediates homeostatic synaptic scaling of AMPA receptors. Neuron 52, 475–484. 10.1016/j.neuron.2006.08.034.

35. Shepherd, J.D., and Bear, M.F. (2011). New views of Arc, a master regulator of synaptic plasticity. Nat Neurosci 14, 279–284. 10.1038/nn.2708.

36. Béïque, J.-C., Na, Y., Kuhl, D., Worley, P.F., and Huganir, R.L. (2011). Arc-dependent synapse-specific homeostatic plasticity. Proc Natl Acad Sci U S A 108, 816–821. 10.1073/pnas.1017914108.

37. Paxinos and Franklin’s the Mouse Brain in Stereotaxic Coordinates, Compact - 5th Edition https://www.elsevier.com/books/paxinos-and-franklins-the-mouse-brain-in-stereotaxic-coordinates-compact/franklin/978-0-12-816159-3.

38. Chiaruttini, N., Castoldi, C., Requie, L.M., Camarena-Delgado, C., Dal Bianco, B., Gräff, J., Seitz, A., and Silva, B.A. (2025). ABBA+BraiAn, an integrated suite for whole-brain mapping, reveals brain-wide differences in immediate-early genes induction upon learning. Cell Reports 44, 115876. 10.1016/j.celrep.2025.115876.

39. Rubinov, M., and Sporns, O. (2010). Complex network measures of brain connectivity: uses and interpretations. Neuroimage 52, 1059–1069. 10.1016/j.neuroimage.2009.10.003.

40. Clauset, A., Newman, M.E.J., and Moore, C. (2004). Finding community structure in very large networks. Phys Rev E Stat Nonlin Soft Matter Phys 70, 066111. 10.1103/PhysRevE.70.066111.

41. Newman, M.E.J., and Girvan, M. (2004). Finding and evaluating community structure in networks. Phys Rev E Stat Nonlin Soft Matter Phys 69, 026113. 10.1103/PhysRevE.69.026113.

